# Accounting for memory crowding prioritizes antigen-driven T-cell clones from single repertoire snapshots

**DOI:** 10.64898/2026.12.06.771777

**Authors:** Amir Asiaee, Polina Bombina, Kevin R. Coombes

## Abstract

After vaccination or infection, a single blood draw cannot easily reveal which T-cell clones just expanded, because lifelong viral exposures fill top ranks with persistent memory clones. Across 560 healthy repertoires from 485 donors, dominant-clone concentration rises with age and is 3.25-fold higher in cytomegalovirus-seropositive than seronegative donors, adjusting for age, sex, and depth. Newly expanding responders instead occupy intermediate clone sizes. We built DecrowdTCR, a single-sample Bayesian ranker combining each donor’s clone-size tail crowding with excess within-sample receptor clustering above healthy blood. In young yellow-fever vaccinees, it lifts verified responders among the top 25 clones from 26.7% by abundance to 58.0%. Frozen and applied across 64 external SARS-CoV-2 patients (1,600 top-25 slots), it recovers 206 top-25 hits versus 122 for abundance and 183 for a constant-tail control. Provided bulk sequencing is deep enough to capture receptor clusters, single-draw screens should adjust for memory crowding rather than clone size alone.

**Highlights:**

- Memory clones crowd top blood T-cell ranks with age and cytomegalovirus
- Newly expanding acute T-cell responders peak at intermediate clone ranks
- DecrowdTCR lifts single-draw responder yield across vaccination and COVID-19
- Depth, dilution, and curation bounds define when single-draw ranking succeeds

**In Brief:** Asiaee et al. show that lifelong memory T-cell expansions crowd the largest clones in adult blood, hiding newly responding cells. By modeling each donor’s clone-size tail crowding alongside receptor clustering, DecrowdTCR prioritizes antigen-driven clones from a single blood draw without a pre-exposure baseline.

## Introduction

High-throughput sequencing of rearranged T-cell receptor (TCR) *β*-chains (*TRB*) provides a direct readout of cellular immunity across infection, vaccination, autoimmunity, and cancer immunotherapy^1–5^. During T-cell development, somatic V(D)J DNA recombination at the *TRB* locus creates rearranged receptor sequences that operationally define T-cell clonotypes (hereafter clones). Controlled vaccination and challenge studies often collect paired pre- and post-exposure blood draws with biological replicates. With paired draws, statistical models of count changes and sampling variation readily separate newly expanding responder clones from baseline fluctuation ^1,2,6^. Routine clinical care, however, usually yields only a single blood draw or tumor biopsy after symptom onset, hospital admission, or surgery. Without a pre-exposure draw, clinicians cannot tell which abundant clones expanded recently and which were already large before exposure.

In any single post-exposure snapshot, newly recruited antigen-specific clones compete against the accumulating imprint of human immunological history. Over adulthood, chronic latent herpesviruses—especially cytomegalovirus (CMV) and Epstein–Barr virus (EBV)—drive a lifelong buildup of long-lived effector-memory T cells^7–11^, a co-evolved ecological imprint framed by keystone organism and keystone epitope theory ^12–14^. These stationary memory clones occupy the largest 10–50 ranks of peripheral blood at frequencies of 0.1% to 5% (10^*−*3^ to 5*×*10^*−*2^). During acute inflammation, non-specific bystander recruitment of unrelated memory clones adds further crowding at the top ranks^15^. Distinguishing stationary memory expansions from newly recruited responders matters biologically because the two populations play different roles. In tumors, for example, virus-specific bystander CD8^+^ memory T cells include CMV-, EBV-, and influenza-reactive clones ^16^. Activating those intratumoral bystanders can eliminate primary tumors through local inflammatory signals (IFN-*γ*, TNF, and nitric oxide) without tumor-specific TCR recognition, whereas endogenous tumor-specific T cells remain necessary for systemic control of distant metastases^17^. By contrast, primary antigen-specific responders start from rare naive precursors ^18^ and expand over roughly two weeks to peak around days 14–15^1,19^. That bounded expansion typically leaves acute clones at intermediate frequencies below the largest pre-existing memory clones. Because clinicians rarely know a patient’s viral history or baseline clone sizes, ranking clones by raw abundance systematically favors stationary memory over newly expanding responders.

Existing experimental and computational strategies try to spot responder clones without a baseline draw in two main ways. Experimentally, labs can physically sort T cells expressing surface activation markers (such as CD38 and HLA-DR) or pair single-cell TCR sequencing with gene-expression markers of recent activation to enrich true responders over resting bystanders ^16,20^. When only bulk sequencing is available, computational methods instead look for sequence convergence—groups of T cells with near-identical antigen-binding loops (complementarity-determining region 3, CDR3) that likely expanded against the same target. Unsupervised clustering tools group similar receptors without needing known antigen labels (CompAIRR ^21^, GLIPH2 ^22,23^, tcrdist3 ^24,25^, ClusTCR ^26^, and TCRgrapher^27^), whereas rare-anomaly detectors such as TCR-RADAR flag unusual sequence motifs even among single-count clones^28^. A key complication is that random V(D)J stitching in the thymus produces certain simple CDR3 sequences far more often than others; such high-probability receptors naturally have many near-identical sequence neighbors even in healthy, unstimulated blood. To separate true antigen-driven waves from this random background, ALICE ^29^ calibrates neighbor counts against theoretical V(D)J generation probabilities (*P*_gen_) from IGoR or OLGA ^30–32^, while VDJtools/TCRNET^33,34^ calibrates against unstimulated control repertoires. Despite these advances, unsupervised clustering still faces sensitivity trade-offs^35^, and supervised machine-learning models trained on known TCR–peptide pairs still lose accuracy sharply on unseen antigens^36^. Separately, case-control studies ask whether disease alters whole-repertoire clonality (such as Simpson concentration, the probability that two random T cells belong to the same clone) ^37,38^. Yet existing single-snapshot methods rely on sequence similarity or epitope prediction while overlooking how donor-specific memory crowding pushes newly expanding responders below the largest blood clones—a shift that misleads both clone prioritization and whole-repertoire clonality comparisons.

Here, we address this gap by explicitly modeling each donor’s top-clone memory crowding to remove stationary bystanders and spotlight newly expanding T-cell waves from a single blood draw. Because T-cell responses are measured across diverse clinical settings and sequencing platforms, any practical method must be tested across the full biological and technical operating regime. We therefore pair four healthy blood cohorts across the human lifespan (including CMV-serotyped donors) with primary yellow-fever vaccination across young UMI-RNA and adult gDNA platforms, heterogeneous multi-center SARS-CoV-2 patients, and shallow single-cell tumor biopsies. These three assay chemistries reflect complementary cost and deployment trade-offs: bulk gDNA is affordable and works on archival clinical blood with roughly one template per cell, bulk UMI-RNA eliminates multiplex PCR bias in research cohorts, and single-cell TCR sequencing pairs receptor calls with transcriptional states at higher per-cell cost and shallower depth. Across public repositories ^39,40^, we first show that top-clone crowding in a repertoire *R* tracks CMV serostatus and age from 0.7 to 74 years. We measure this crowding with a single-sample index Ω(*R*) computed after merging nearly identical duplicated V-gene copies (paralogs) so short-read aligners do not split one clone into two. Our DecrowdTCR framework estimates each donor’s top-clone crowding directly from one clone-count table and assay-matched healthy control pools. It then down-weights solitary top-ranked clones to spotlight mid-frequency acute waves. Formally, DecrowdTCR models stationary memory clones as a heavy power-law tail and acute responders as a mid-frequency peak, yielding a closed-form Bayesian log-odds score. It combines each donor’s upper-tail decay slope 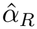 (how steeply the largest clone sizes drop off) with excess sequence similarity above healthy background blood. That similarity signal measures whether multiple independent DNA rearrangements encode the same TCR amino-acid chain or whether a clone has more single-mismatch sequence neighbors than expected in unstimulated donors, capturing convergent expansion across independent lineages. We learn the compact acute-burst and similarity weights once on primary yellow-fever vaccination—where day-0 baselines, peak day-14–15 kinetics, and independent effector and peptide–MHC multimer sorts (reagents that physically tag antigen-specific T cells) provide clean ground truth—and then apply the frozen model without retraining or ground-truth labels to 64 external SARS-CoV-2 patients and alternative clone definitions. Finally, we derive exact analytical bounds on sequencing depth and polyclonal dilution, explaining why shallow single-cell tumor biopsies lose sequence-convergence signals and why diverse acute waves often lower rather than raise global clonality. Paired with public-repository curation checks, these bounds define when sequence-only single-snapshot ranking succeeds.

## Results

### Expansion of the most abundant memory clones tracks CMV serostatus and age, leaving newly expanding acute responders at intermediate clone ranks

To quantify top-rank memory crowding directly from a single blood repertoire, we assembled 560 healthy blood gDNA repertoires from 485 unique donors aged 0.7–74.0 years across four public cohorts, including 125 CMV-serotyped donors. Comparing bulk repertoires across studies is difficult because public *TRB* datasets filter single-count clones (singletons) inconsistently ^39,40^. Moreover, RNA libraries with unique molecular identifiers (UMIs) count tagged mRNA molecules per cell^41,42^, whereas genomic DNA (gDNA) ImmunoSEQ libraries count one DNA template per rearranged chromosome. Focusing strictly on multi-copy clones removes sensitivity to missing singletons across both platforms and curbs depth bias. We compute our crowding index in three steps. First, we pool duplicated V-gene paralogs by subfamily so aligners do not split identical clones. We then retain the top 1,000 multi-copy clones as the repertoire core (or all multi-copy clones when fewer exist). Second, we compute each core clone’s share of total core counts 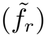 and sum their squares. Third, we take the base-ten logarithm to define dominant-clone concentration Ω(*R*) (Figure 1A; STAR Methods). Higher (less negative) values relative to an even core indicate heavier crowding by a few giant clones.

**Figure 1:**
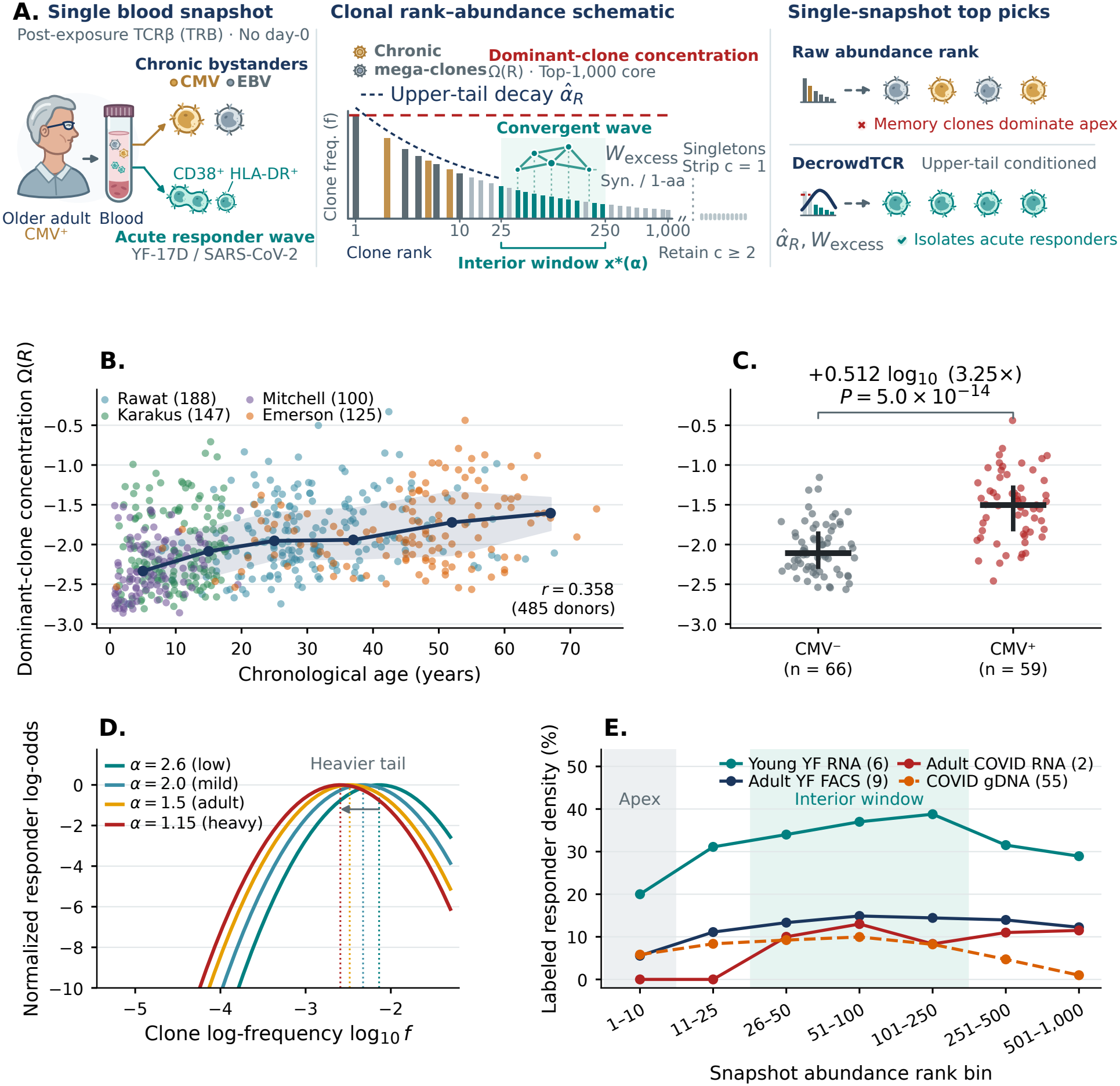
Dominant-clone concentration, lifespan and CMV gradients, crowding-adjusted log-odds, and empirical acute responder ranks. **A**. Single-snapshot *TRB* (*TCRβ*) clone prioritization without a day-0 baseline: chronic memory clones crowd the repertoire apex quantified by dominant-clone concentration Ω(*R*) over the top 1,000 non-singleton (*c*_*i*_ *≥*2) clones, whereas acute responders peak at an interior window *x*^*∗*^(*α*) enriched for background-calibrated convergent waves (*W*_excess_). DecrowdTCR estimates each donor’s upper-tail decay 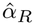 and combines it with *W*_excess_ to separate acute responders from solitary apex memory clones. **B**. Dominant-clone concentration Ω(*R*) across *n* = 560 healthy blood repertoires from 485 unique donors spanning 0.7–74.0 years across four gDNA cohorts (Rawat *n* = 188, Karakus *n* = 147, Mitchell *n* = 100 from 25 longitudinal control donors, Emerson *n* = 125; unique-donor two-sided Spearman *r* = 0.358, *P* = 4.13 *×*10^*−*16^; cohort-adjusted donor-clustered slope +0.0107 log_10_ yr^*−*1^, *P* = 2.31*×*10^*−*8^). Navy curve and shaded ribbon show median and interquartile range (IQR) across six right-closed age brackets ( *≤*10 to (60, 74] years). **C**. Construct validity against measured CMV serostatus in Emerson (*n* = 125: 66 CMV^*−*^ vs. 59 CMV^+^ donors) on the identical Ω(*R*) scale; horizontal and vertical bars show median ( *−*2.11 vs. *−*1.50) and IQR. Bracket reports the covariate-adjusted CMV shift (+0.512 log_10_ units, 3.25*×* linear-scale concentration, *P* = 4.99*×*10^*−*14^; age, sex, and sequencing depth adjusted). **D**. Analytical responder log-odds Λ(*x*; *α*) (normalized to peak 0) across clone log-frequency log_10_ *f* under four illustrative Pareto background tail indices (*α ∈ {*2.6, 2.0, 1.5, 1.15*}* ) and a log-normal acute burst (*µ*_1_ = *−* 6.8, *σ*_1_ = 0.85; Equation 2); dotted lines mark peak locations log_10_ *f* ^*∗*^(*α*) = *x*^*∗*^(*α*)*/* ln 10, shifting left under heavier tails (gray arrow). **E**. Mean empirical percentage of verified acute responder clones across snapshot abundance rank bins in young yellow fever (YF-17D) vaccinees (Pogorelyy RNA, *n* = 6), adult YF-17D day-14 CD38^+^HLA-DR^+^ FACS enrichment *≥*5 *×* over PBMCs (DeWitt, *n* = 9), adult mild COVID-19 RNA (Minervina, *n* = 2), and expanding COVID-19 gDNA (ImmuneCODE, *n* = 55 of 62 evaluable patients); shading highlights the depleted apex (ranks 1–10) and interior responder window (ranks 26–250).

Across these healthy blood gDNA repertoires ^10,37,38,43^, older donors showed markedly higher dominant-clone concentration than children and young adults (Figure 1B and Supplementary Table 1). The four cohorts spanned pediatric and young-adult controls (Mitchell et al.^37^ and Karakus et al. ^43^), broad-age controls (Rawat et al. ^38^), and an age-stratified cohort including four participants under age eighteen (Emerson et al. ^10^; details in STAR Methods). Using one baseline repertoire per donor, Ω(*R*) correlated positively with age (two-sided Spearman *r* = 0.358). Cohort-adjusted regression with donor-clustered standard errors confirmed this age gradient, and the same trend held within Emerson alone. Within the non-singleton core, the median combined share of the largest clones (Apex_25_) more than doubled from 22.2% in children to 52.8% in the oldest adults. Separately, across serial draws from healthy adolescents followed up to four years in Karakus ^43,44^, first- and last-draw Ω(*R*) rankings correlated tightly (Spearman *r* = 0.847). Excluding three probable repeat donors left this stability nearly unchanged (Supplementary Table 12).

A single chronic latent virus—CMV—was associated with a concentration shift comparable to decades of cross-sectional age difference (Figure 1C, Figure S1, and Supplementary Table 12). We linked all 125 Emerson healthy repertoires to measured CMV serostatus^10^ and fitted robust regressions adjusting for age, sex, and sequencing depth (STAR Methods). CMV seropositivity was associated with a 3.25-fold higher unlogged dominant-clone concentration and a 1.58-fold higher top-25 core share. By contrast, sequencing depth showed no measurable effect. This CMV association held nearly unchanged across all four clone definitions: whole V-subfamily pooling, Omer et al. indistinguishable V-gene sets ^45^, exact nucleotide/V/J keys, and amino-acid sequences. Adding CMV serostatus to the Emerson regression cut the cross-sectional age slope nearly in half (Figure S1C). Although bulk counts cannot prove the target antigen of an unlabeled clone, these checks anchor Ω(*R*) to chronic viral memory inflation rather than sequencing depth ^11^.

Why does a heavy-tailed memory background break raw abundance ranking? Newly expanding acute clones divide over a bounded two-week window and cluster at intermediate sizes. By contrast, years of chronic viral stimulation build a heavy tail of giant memory clones that outnumber acute responders at the repertoire apex. Formally, we modeled stationary memory clones above a core cutoff with a Pareto power-law density governed by tail-decay slope *α* ^46^, where smaller *α* means top clone sizes taper more slowly. Modeling acute responder log-frequencies as a bell-shaped normal burst yields a downward-curving log-odds curve Λ(*x*; *α*) peaking at an interior log-frequency *x*^*∗*^(*α*) (Equation 2 in STAR Methods; Supplementary Note 1). Whenever this optimum lies inside the core, a heavier memory tail pulls *x*^*∗*^(*α*) downward while pushing the expected maximum background log-frequency upward (Figure 1D and Supplementary Table 2). Heavy upper-tail crowding therefore pushes the modeled responder optimum below the largest background clones.

Empirical viral datasets confirmed this top-rank depletion across four cohorts and two sequencing platforms (Figure 1E and Supplementary Table 3). We examined adult yellow-fever (YF-17D) vaccinees in DeWitt (gDNA) ^1^ and young twin vaccinees in Pogorelyy (UMI-RNA) ^2^. We paired them with adult COVID-19 donors in Minervina (UMI-RNA) ^3^ and evaluable multi-center SARS-CoV-2 patients in ImmuneCODE (gDNA, spanning expanding and contracting pairs)^47^. In DeWitt, we tracked both longitudinal expansion (Track A) and same-day fluorescence-activated cell sorting (FACS) enrichment of activated CD38^+^HLA-DR^+^ effectors over peripheral blood mononuclear cells (PBMCs, Track B). Within the ten largest clones, verified responders accounted for fewer than 6% across DeWitt Tracks A and B, Minervina, and expanding ImmuneCODE pairs. Most top-ranked clones were already abundant in the paired reference draw. Labeled responder density surged at intermediate ranks across every cohort, peaking at 38.8% in young Pogorelyy vaccinees and 14.9% in DeWitt sorted effectors. By contrast, raw unnormalized presence in the activated sort fell monotonically from the top ranks downward because abundant PBMC clones clear a raw count cutoff without being enriched in the activated-cell fraction. Together, these findings establish that dominant-clone crowding tracks CMV serostatus and age, and that longitudinally defined and enrichment-defined responders are more frequent at intermediate ranks than among the ten largest clones.

### Adjusting clone abundance for upper-tail memory crowding transfers across sequencing assays and enriches antigen-specific effectors without needing a baseline blood draw

To test whether adjusting clone abundance for top-rank memory crowding improves responder recovery across assays and age groups, we built DecrowdTCR. Because clinical draws rarely include donor age, CMV status, or human leukocyte antigen (HLA) genotype, DecrowdTCR infers crowding directly from one repertoire table in two steps. First, after merging V-gene paralogs, we standardize each productive non-singleton clone’s log core frequency within its V-subfamily, J-gene, and CDR3-length stratum against assay-matched healthy control pools to obtain *z*_core,*i*_. DecrowdTCR then selects the top 1,500 clones by *z*_core_ (above threshold *u*_*R*_) and estimates each donor’s upper-tail decay slope 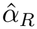 directly from those clones without labels (STAR Methods). Heavy-tailed (small-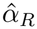) repertoires automatically penalize solitary top-ranked clones, whereas steeper-tailed (large-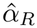) repertoires keep stronger weight on high-*z*_core_ clones.

Second, DecrowdTCR sums two data-driven log-odds terms. The crowding-adjusted abundance term *A*_*R*_(*z*_core,*i*_) (Equation 2; STAR Methods) pairs each donor’s inferred tail slope 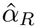 with acute-burst parameters fitted once across equally weighted training donors. A direction-constrained logistic regression term then rewards two convergence signals above healthy background expectations. These signals are independent DNA rearrangements encoding the same *TRB* amino-acid chain (*S*_ex_) and abundance-weighted amino-acid neighbors differing at one interior residue (*M*_ex_), plus their co-occurrence. The same term penalizes clones frequently shared across healthy donors and atypical CDR3 loops lacking conserved terminal residues or canonical lengths. We evaluate accuracy by labeled-hit yield—the percentage of verified responders among the top-ranked candidates (distinct from total repertoire recall).

DecrowdTCR transferred robustly across sequencing platforms, template chemistry, and donor age (Figure 2A and Supplementary Table 4). Training solely on adult gDNA vaccinees (DeWitt) and scoring young UMI-RNA vaccinees (Pogorelyy) without retraining more than doubled top-25 yield, from 26.7% under raw abundance to 54.0% (58.0% under leave-one-family-out cross-validation). Conversely, training only on young UMI-RNA vaccinees more than doubled adult gDNA recovery in both DeWitt longitudinal expansion and same-day FACS effector enrichment. Within-cohort cross-validation lifted adult yields further, whereas unnormalized raw FACS presence favored raw abundance (Supplementary Table 11). Finally, freezing pooled yellow-fever weights and scoring external adult COVID-19 draws from Minervina^3^ without retraining raised longitudinal yield from 0.0% to 36.0%. Matching gains held at deeper budgets and in clean external viral peptide–MHC dextramer and MIRA database overlap^3,47^.

**Figure 2:**
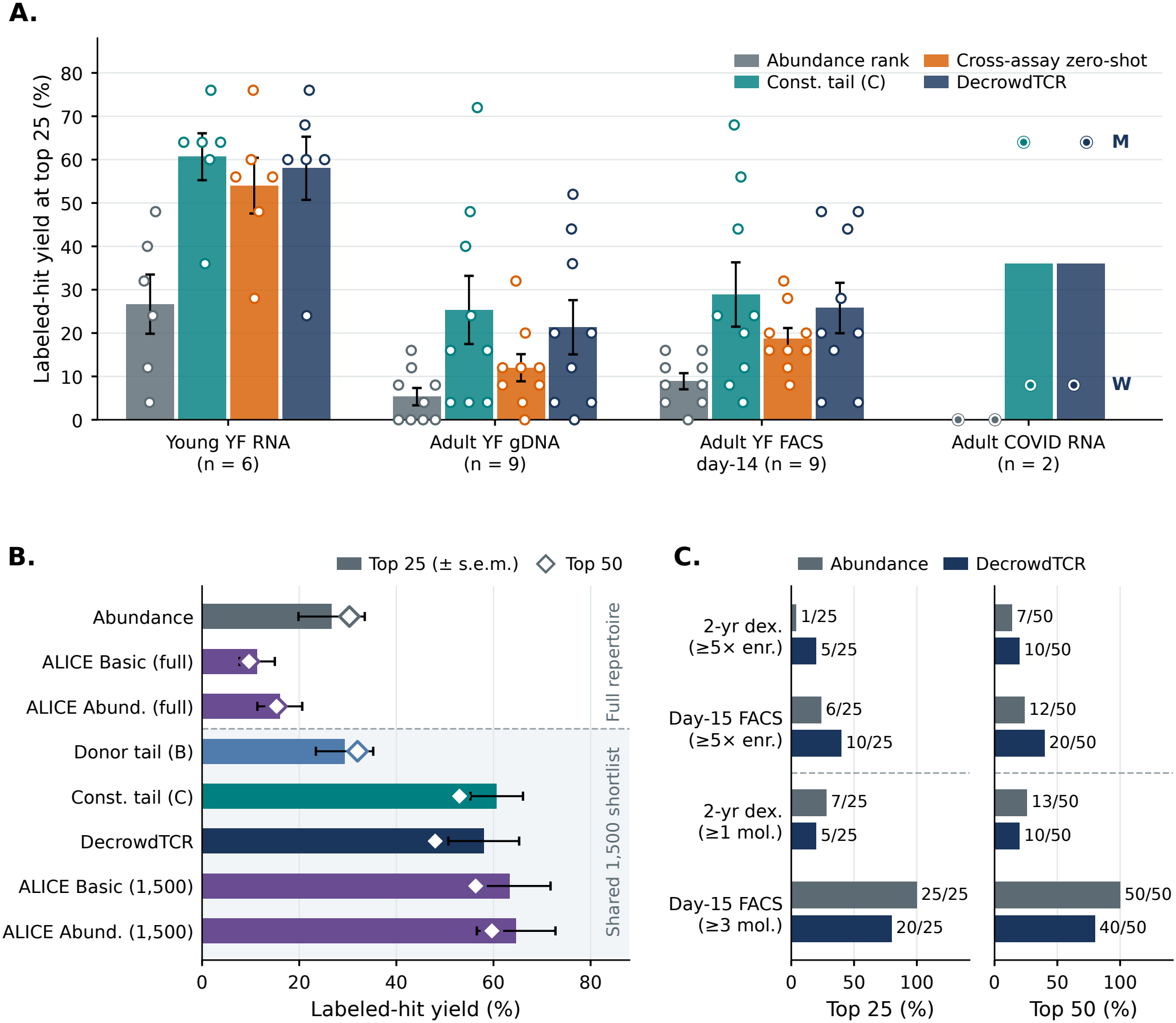
Upper-tail crowding conditioning enables bidirectional cross-assay transfer, clarifies ALICE eligibility effects, and lifts fold-enriched effector and memory recovery. **A**. Top-25 labeled-hit yield across four evaluation tracks comparing abundance ranking, constant-tail control fixing 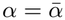 (C), cross-assay zero-shot transfer where defined (DeWitt adult gDNA *↔* Pogorelyy young UMI-RNA), and out-of-sample DecrowdTCR (bars show mean *±* s.e.m. with individual donor circles overlaid for *n* = 6 Pogorelyy YF RNA, *n* = 9 DeWitt YF gDNA, and *n* = 9 DeWitt day-14 FACS enrichment; for *n* = 2 Minervina COVID-19 RNA scored with frozen pooled yellow-fever weights, individual donors M [64%] and W [8%] are shown directly without s.e.m. bars). **B**. Head-to-head comparison on Pogorelyy day-15 UMI-RNA snapshots (*n* = 6 donors) grouped into full-repertoire pipelines versus models restricted to the shared top-1,500 *z*_core_ shortlist (shaded region), comparing abundance, donor-tail abundance alone (B), constant-tail plus sequence marks (C), exact OLGA 1.3.0-calibrated ALICE (basic and abundance-ranked variants), and DecrowdTCR at top-25 (solid bars, mean *±* s.e.m.) and top-50 (open white diamonds, mean) budgets. **C**. Baseline-free physical specificity on held-out Pogorelyy donor S1 day-15 PBMC comparing abundance (slate) and DecrowdTCR (navy) across side-by-side top-25 and top-50 budgets with exact hit counts at bar tips, separating fold-enriched endpoints (*≥* 5*×* over independent day-15 replicate-2 PBMC: 2-year HLA-A^*∗*^02 : 01 NS4b-dextramer and day-15 CD8^+^HLA-DR^+^CD38^+^ FACS) from raw unnormalized sorted presence (*≥* 1 dextramer molecule; *≥* 3 FACS molecules).

Benchmarking against exact OLGA-calibrated ALICE ^29,31^ on Pogorelyy peak-response repertoires revealed a surprise: candidate filtering, not just the scoring formula, flipped which method won (Figure 2B and Supplementary Tables 5 and 11). At bulk blood depth, 62.6% of verified acute responders lacked an interior single-mismatch neighbor, limiting pure sequence-neighbor tools on unfiltered repertoires. On the full OLGA-mapped repertoire, ALICE reached at most 16.0% top-25 yield versus 58.0% for DecrowdTCR, trailing raw abundance and standardized *z*_core_ alone. Matching candidate counts at ALICE’s native significance cutoff likewise favored DecrowdTCR in every donor. Restricting both ALICE variants and DecrowdTCR to the same top-1,500 *z*_core_ shortlist, however, reversed the ordering. Within this shared shortlist, top-25 yield was 63.3% for ALICE Basic, 64.7% for ALICE Abundance, and 58.0% for DecrowdTCR, with identical ordering at deeper budgets. Reference-standardized candidate screening is therefore the decisive step that unlocks recombination-calibrated neighborhood enrichment, pointing to a natural hybrid of our shortlist and OLGA-based scoring.

Next, we tested whether DecrowdTCR recovers physically sorted effector and two-year viral memory clones in held-out donor S1, excluding family S from training (Figure 2C and Supplementary Tables 5 and 11). We evaluated day-15 replicate 1 against two independent cell sorts: contemporaneous activated CD8^+^HLA-DR^+^CD38^+^ effectors and two-year memory T cells tagged with a peptide–MHC dextramer for the immunodominant yellow-fever NS4b epitope. To prevent the scored library from acting as its own baseline, we measured fold enrichment ( *≥* 5*×*) against the independent replicate-2 PBMC draw alongside raw sorted presence. DecrowdTCR raised top-25 effector enrichment from 24.0% under abundance to 40.0% (56.0% under direct DeWitt transfer) and lifted two-year NS4b-dextramer enrichment five-fold, from 4.0% to 20.0%. Parallel gains held at deeper budgets, on replicate longitudinal expansion, and on curated VDJdb matches ^48^. Removing PBMC normalization reversed this contrast across both sorts because abundant PBMC clones clear a raw count cutoff without being enriched over whole blood. Thus, in held-out donor S1, DecrowdTCR recovered more fold-enriched effector and memory clones, whereas unnormalized sorted presence generally favored abundance.

### Frozen crowding-adjusted scoring improves acute responder prioritization across 64 external SARS-CoV-2 patients, especially in crowded repertoires

To separate the contributions of reference standardization, the crowding-shaped abundance curve, sequence convergence, and donor-specific upper-tail conditioning to external performance, we locked all model parameters on the 15 yellow-fever development donors (twelve independent family or donor clusters, evaluated by nested cross-validation) before testing on 64 independent external SARS-CoV-2 patients. Two Minervina UMI-RNA donors were standardized against unrelated Pogorelyy pre-exposure RNA. The remaining 62 evaluable ImmuneCODE gDNA patients ^47^ spanned four hospital sites: Institute for Systems Biology (ISB, clinical INCOV cohort^49^), NIH/NIAID, Discovery Life Sciences (DLS), and Hospital Universitario 12 de Octubre (HUniv). All 62 were standardized against 60 unrelated Emerson healthy donors ^10^. Including two additional identity-verified ImmuneCODE pairs holding fewer than three responders yielded identical hit totals and test statistics (Supplementary Table 11).

Across all 64 external SARS-CoV-2 patients, nested component testing quantified each model addition on exact top-25 hit counts (Figure 3A,B and Supplementary Tables 6 and 11). We refer collectively to convergence, healthy-sharing, and canonical-loop features as sequence marks. Raw core abundance (Model A) recovered 122 hits (7.6%), and reference standardization (A^+^) added a modest increment. Introducing the crowding-shaped abundance curve (Equation 2) without sequence marks produced the largest single jump, outperforming abundance under both a fixed training-median tail (A_const_) and donor-specific 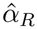 (B_donor_). Combining sequence marks with the fixed tail (Model C, C_const_) yielded 183 hits. Full DecrowdTCR (Model D, D_prop1_) reached 206 hits (12.9%), with full ladder counts, refitted or shuffled-tail controls, and deeper budgets detailed in the supplement.

**Figure 3:**
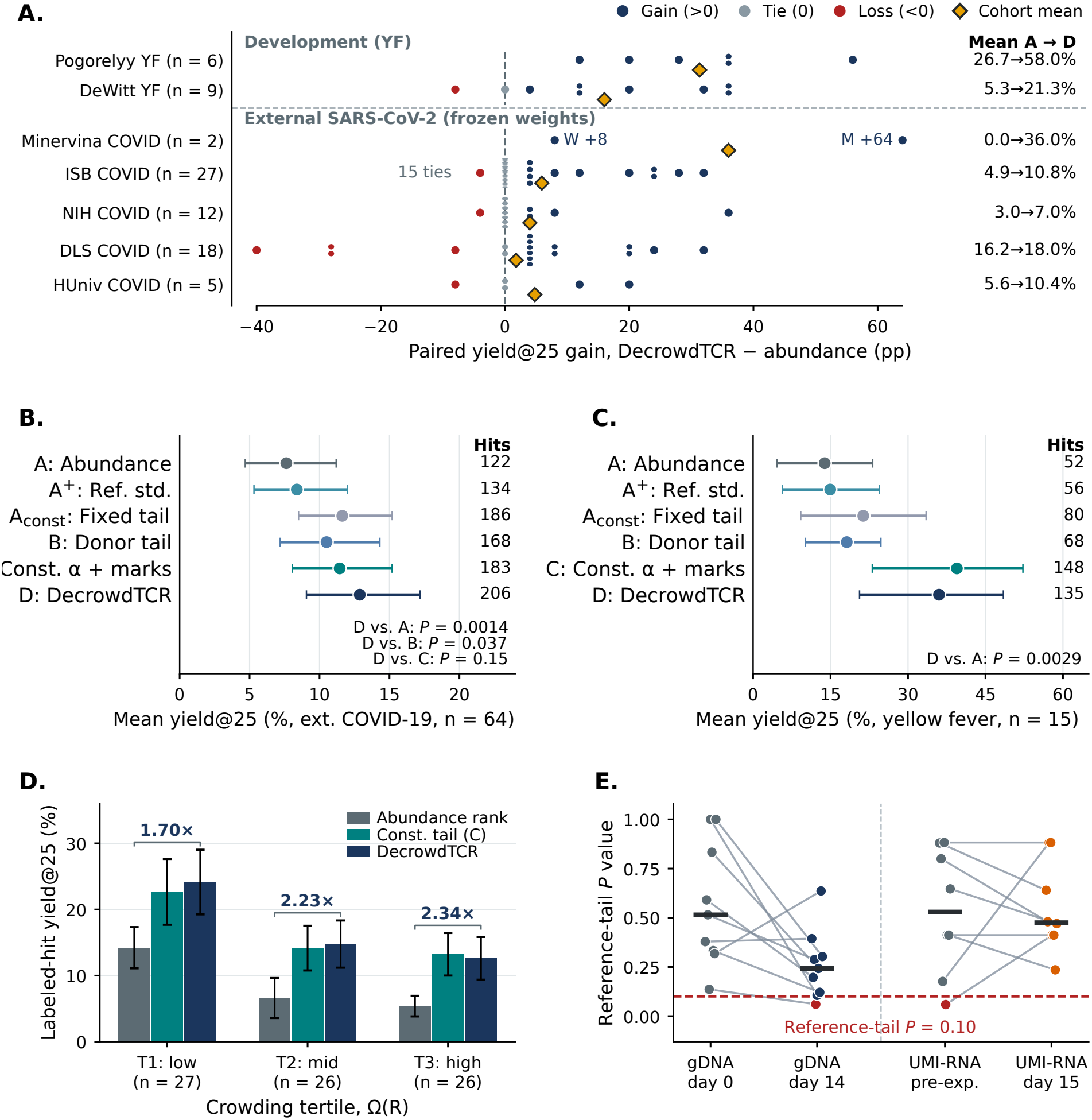
Multi-cohort paired gains, nested component ablation, crowding strata, and paired resting-blood reference-tail checks. **A**. Donor-level paired top-25 yield gain (DecrowdTCR minus abundance, percentage points) across all seven autologous longitudinal cohorts (*N* = 79 donors: 15 yellow-fever development donors across 12 family/donor clusters and 64 external SARS-CoV-2 patients scored with frozen yellow-fever weights). Dots show individual donors colored by outcome (navy gain, slate tie, crimson loss), gold diamonds mark cohort means, and the right column reports cohort mean yield shifts (Abundance *→* DecrowdTCR). **B**. Stepwise component ablation across the 64 external SARS-CoV-2 patients (1,600 top-25 slots) comparing raw abundance (A), reference standardization (A^+^), unmarked constant-tail abundance (A_const_), donor-tail development donors (375 top-25 slots; 12 independent clusters). **D**. Mean top-25 labeled-hit yield (*±* s.e.m.) across all 79 abundance alone (B_donor_), constant yellow-fever median tail 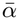 with sequence marks (C), and full DecrowdTCR (D). Points and whiskers show donor means and 95% confidence intervals from 4,000 cluster-bootstrap draws; the right column lists total top-25 hits (122 to 206) with two-sided paired Wilcoxon *P* values. **C**. Corresponding nested ablation across the 15 yellow-fever donors stratified into equal tertiles of dominant-clone concentration Ω(*R*), with brackets reporting pooled hit ratios ( ∑D*/* ∑A: 1.70 *×*, 2.23 *×*, and 2.34 *×*). **E**. Paired within-donor empirical reference-tail *P* values ^50^ comparing resting unstimulated versus acute post-exposure blood in gDNA (DeWitt day 0 vs. day 14, *n* = 9 pairs, calibrated against 65 disjoint Emerson healthy donors) and UMI-RNA (Pogorelyy day *−*7 and Minervina pre-pandemic 2018 vs. day 15, *n* = 8 pairs, calibrated against held-out pre-exposure libraries); horizontal bars show medians. At the dashed *P ≤* 0.10 cutoff, 1 of 17 resting samples and 1 of 17 acute samples were flagged (5.9% each).

Paired statistical testing confirmed clear top-25 gains over raw abundance and unmarked donor-tail abundance, while personalizing 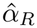 over a fixed tail remained modest (Figure 3B and Supplementary Table 11). Relative to raw abundance, DecrowdTCR added +84 hits (two-sided paired Wilcoxon *P* = 0.0014), with parallel gains at deeper budgets. Over unmarked donor-tail abundance (B_donor_), it added +38 hits (*P* = 0.037). Holding sequence marks fixed, personalizing 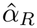 over constant 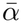 (D_prop1_ vs. C_const_) added +23 hits, a positive but non-significant two-sided increment (*P* = 0.15; deeper budgets, win–loss counts, one-sided checks, and confidence intervals in the supplement). External viral database overlap showed a similar modest edge for DecrowdTCR on the clean MIRA-plus-dextramer union, whereas sparse MIRA-only matches slightly favored abundance.

Three sensitivity controls verified that external gains did not depend on self-inclusion of the scored clone, coarse V-subfamily pooling, or specific regularization settings (Supplementary Table 11). First, recomputing each donor’s tail slope without the scored clone (leave-clone-out 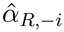) preserved recovery almost identically (205 vs. 206 hits). Second, preserving finer V-gene resolution—via Omer et al. indistinguishable V-gene sets ^45^ or exact nucleotide/V/J keys—maintained significant gains over raw abundance (*P ≤* 0.0019) and donor-tail abundance alone. Third, sweeping shortlist cutoffs, burst-scale priors, and logistic penalties kept Model D ahead of Model C across every tested setting.

Across the yellow-fever development set and the pooled 79-donor benchmark, DecrowdTCR nearly doubled pooled top-25 responder yield (Figure 3A,C and Supplementary Table 6). Within yellow fever, recovery rose from 13.9% under abundance to 36.0% under DecrowdTCR (exact two-sided cluster Wilcoxon *P* = 0.0029). Fixed-tail C_const_, however, slightly exceeded D_prop1_ in this smaller development cohort. Across all pooled donors, DecrowdTCR lifted yield from 8.8% to 17.3% (+167 hits, *P <* 10^*−*4^), with cluster counts, hit totals, and deeper-budget yields in the supplement.

Stratifying all donors into equal tertiles of Ω(*R*) showed why memory crowding breaks raw abundance ranking (Figure 3D and Supplementary Table 6). From lowest crowding (T1) to highest crowding (T3), raw abundance top-25 yield collapsed 2.6-fold, from 14.2% to 5.4%. Over half of donors in the more crowded tertiles had zero abundance hits. DecrowdTCR delivered positive absolute gains in every tertile and lifted the pooled hit ratio over abundance from 1.70*×* in T1 to 2.34*×* in T3. Donor-level absolute gain did not correlate with Ω(*R*). Likewise, 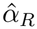 correlated only modestly with Ω(*R*) (*r* = *−* 0.366 across external patients) because Ω(*R*) reflects squared mass among the largest clones whereas 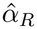 measures tail decay across the full shortlist.

Because DecrowdTCR prioritizes clones within an identified post-exposure draw, we next tested whether a whole-repertoire convergence total could separate acute infection from resting blood without clinical context. We evaluated a repertoire-wide convergent burst score *B*(*R*) summing background-subtracted DNA and amino-acid convergence across top standardized clones (STAR Methods). Across all 17 paired resting and acute libraries, we calibrated a cutoff targeting a 10% empirical false-positive rate ^50^ using disjoint healthy Emerson gDNA donors and held-out pre-exposure UMI-RNA libraries. At this threshold, *B*(*R*) flagged identical shares (5.9%, one of 17) of resting and acute samples (Figure 3E). Thus, DecrowdTCR transfers reliably across pathogens for clone prioritization within post-exposure draws, whereas whole-repertoire convergence totals failed to separate acute from resting blood, consistent with pre-existing convergent memory clusters in deep resting repertoires.

### Sequencing depth, polyclonal dilution of global clonality, and repository preprocessing hazards bound when single-snapshot prioritization succeeds

How deeply must a blood or tumor sample be sequenced to detect convergent T-cell waves? Convergent-wave features require sampling multiple independent lineages recognizing the same epitope, imposing a steep depth barrier in shallow single-cell biopsies^4,20,51^. Consider independent Poisson sampling of productive molecules across secondary convergent lineages, conditional on observing a primary clone. In shallow repertoires, the probability of capturing at least two molecules from any secondary lineage collapses quadratically with sequencing depth (*N* ^2^; STAR Methods and Supplementary Note 1). For illustration, suppose two equally abundant secondary lineages each sit at frequency 3 *×*10^*−*5^. Reaching a 50% detection probability then requires at least 35,933 sampled molecules (Figure 4A). At a typical shallow single-cell depth of 3,000 cells, detection probability collapses to 0.76% (Supplementary Table 2).

**Figure 4:**
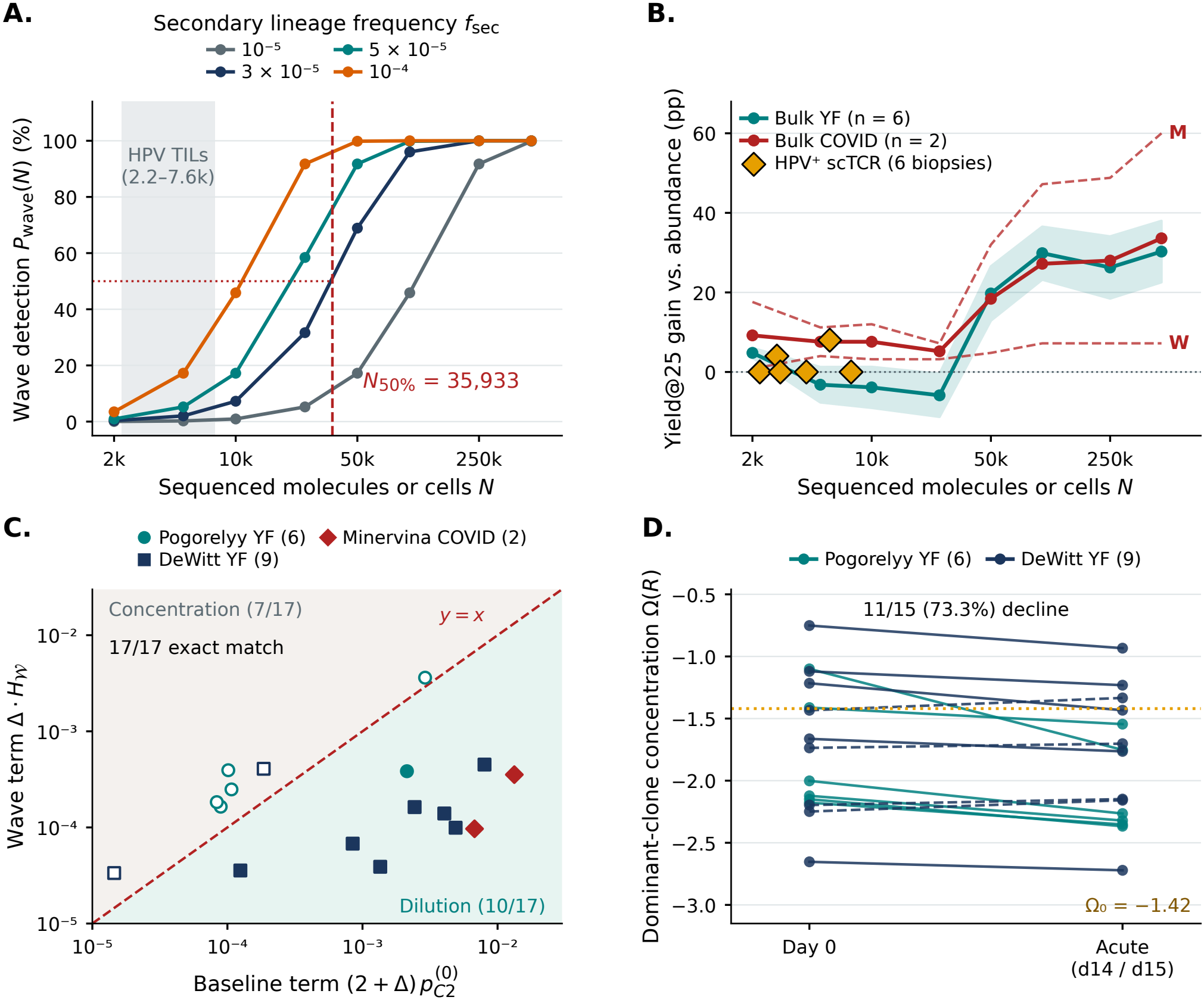
Quadratic sampling-depth collision scaling, within-donor downsampling, the exact polyclonal dilution boundary, and longitudinal concentration shifts. **A**. Analytical conditional Poisson probability *P*_wave_(*N* ) = *P* (max_*m*_ *C*_*m*_ *≥*2) of detecting at least one count-two secondary convergent lineage (*M* = 2) across sequencing depths *N* = 2,000–500,000 for secondary frequencies *f*_sec_*∈ {*10^*−*5^, 3 *×* 10^*−*5^, 5 *×*10^*−*5^, 10^*−*4^ *}*(Supplementary Note 1, Proposition 2). Gray shading spans shallow droplet scTCR-seq depths (2,210–7,576 cells); the dashed crimson line marks the 50% threshold *N*_50%_ = 35,933 molecules at *f*_sec_ = 3 *×* 10^*−*5^. **B**. Controlled within-donor top-25 yield gain of DecrowdTCR over abundance across random subsampling depths (*N* = 2 *×* 10^3^ to 5 *×* 10^5^ molecules; five draws per donor and depth). Teal curve and ribbon show Bulk YF mean *±* s.e.m. (*n* = 6); crimson solid curve shows Bulk COVID mean (*n* = 2) alongside individual dashed trajectories for donors M and W. Gold diamonds overlay descriptive yield differences across six PD-1^+^CD8^+^ TIL scTCR-seq biopsies from three HPV^+^ head and neck cancer patients (Eberhardt; *N* = 2,210–7,576 cells). **C**. Exact polyclonal dilution log–log phase plane testing Equation 5 (Δ *·H*_*W*_ *<* (2 + Δ) 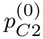 ) across all 17 acute snapshots (Pogorelyy *n* = 6, DeWitt *n* = 9, Minervina *n* = 2), comparing full acute repertoires against responder-removed backgrounds. All 10 filled points below the dashed diagonal *y* = *x* diluted global Simpson concentration (10*/*17 = 58.8%), and all 7 open points above *y* = *x* raised it (17*/*17 exact sign match). **D**. Paired baseline-to-acute trajectories of dominant-clone concentration Ω(*R*) across 15 yellow-fever vaccinees (Pogorelyy *n* = 6, day 0 *→* 15, teal; DeWitt *n* = 9, day 0 *→* 14, navy; solid lines decline, dashed lines rise). Overall, 73.3% (11 of 15) declined during acute expansion, including all 5 of 5 donors above baseline Ω_0_ = *−*1.42 (dotted gold line).

Within-donor downsampling of intact bulk UMI-RNA repertoires confirmed a steep empirical transition in ranking gain once depth reached 50,000 molecules (Figure 4B). Across repeated random subsamples spanning shallow to deep bulk coverage, DecrowdTCR’s top-25 gain over abundance hovered near or below zero at shallow depths where convergent marks remained sparse. At or above this threshold, gains jumped sharply to +18 to +34 percentage points in both yellow fever and COVID-19.

To examine this shallow-depth regime in clinical biopsies, we descriptively evaluated six single-cell PD-1^+^CD8^+^ tumor-infiltrating lymphocyte (TIL) biopsies from three HPV-positive head and neck cancer patients (Eberhardt^4^; Figure 4B and Supplementary Table 7). Biopsy depths ranged from 2,210 to 7,576 cells. We scored each biopsy against matched HPV peptide–MHC tetramer sorts, retaining the first valid *TRB* per barcode (excluding multi-*TRB* barcodes gave identical yields). Four biopsies tied raw abundance, and two showed modest top-25 gains of up to +8.0 percentage points. Sequence-only gains therefore remain small and inconsistent at shallow single-cell depths.

Counterintuitively, a large surge of newly expanding antigen-specific T cells often lowers—rather than raises—global Simpson concentration, while global diversity indices can remain flat despite active clonal turnover^52^. An exact mixture identity explains this effect for a newly recruited responder wave disjoint from the background (Equation 5 in STAR Methods; extended to responders already present at baseline in Supplementary Note 1). When a newly recruited polyclonal wave is sufficiently diverse relative to background concentration, its added cell mass dilutes giant memory clones faster than it contributes squared clone mass, lowering overall Simpson concentration. Across all 17 acute snapshots (Pogorelyy, DeWitt, and Minervina), Equation 5 matched the observed sign in every case (Figure 4C and Supplementary Table 8). Specifically, 58.8% showed lower full-repertoire Simpson concentration than after computationally removing labeled responders. Separately, paired baseline-to-acute trajectories showed declining dominant-clone concentration Ω(*R*) in 73.3% (11 of 15) of yellow-fever vaccinees, including all five donors with the most crowded baselines (Figure 4D). Evaluating independent baseline technical replicates preserved these declines while removing shared-baseline coupling (Supplementary Table 12).

Beyond biological dilution, three preprocessing and cohort-design hazards in public TCR repositories can distort clone-ranking benchmarks and case-control diversity studies: V-paralog splitting, sample-identity errors, and demographic age imbalance. First, duplicated *TRBV* paralogs on chromosome 7q34 share identical short-read coding segments, causing aligners to split identical CDR3 DNA rearrangements across separate V-gene calls^45^. On Pogorelyy donor S2, reference-scoring top-50 recovery rose from 54.0% under exact V/J matching to 58.0% under Omer et al. indistinguishable V-gene sets ^45^ and 62.0% under whole V-subfamily pooling (Figure 5A and Supplementary Table 9). Leaving paralogs uncollapsed also split single DNA rearrangements into separate rows that mimicked convergent clones. Across the nine DeWitt day-14 libraries, this artifact generated 2,865 spurious synonymous groups containing only one DNA sequence.

**Figure 5:**
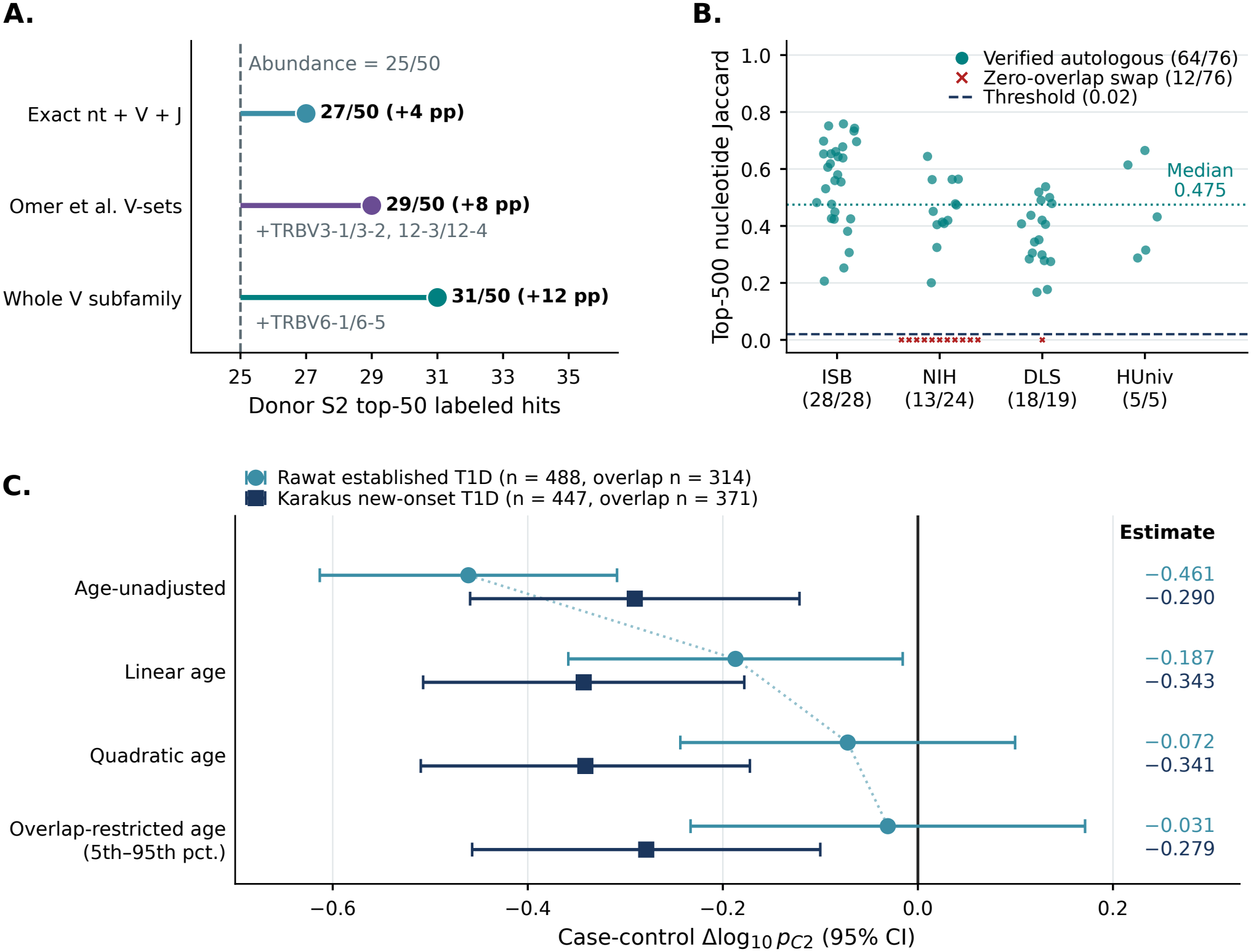
Public-repository preprocessing checks and age-adjustment sensitivity in TCR benchmarks. **A**. Donor S2 top-50 labeled-hit recovery for V/J/length reference scoring (*z*_core_) relative to the raw abundance baseline (25*/*50, dashed vertical line) across three clonotype matching keys: exact nucleotide CDR3, V gene, and J gene (27*/*50 = 54.0%, +4 pp), Omer et al. indistinguishable V-gene sets (29*/*50 = 58.0%, +8 pp, rescuing *TRBV3-1* /*TRBV3-2* and *TRBV12-3* /*TRBV12-4* ), and whole *TRBV* subfamily canonicalization (31*/*50 = 62.0%, +12 pp, additionally rescuing identical-CDR3 *TRBV6-1* /*TRBV6-5* rows; full caller-combination matrix in Supplementary Table 9). **B**. Nucleotide Jaccard overlap among the top 500 clones across all 76 candidate longitudinal COVID-19 patient pairs in ImmuneCODE (ISB 28*/*28, NIH/NIAID 13*/*24, Discovery Life Sciences [DLS] 18*/*19, Hospital Universitario 12 de Octubre [HUniv] 5*/*5 accepted above threshold 0.02, dashed navy line; verified median 0.475, dotted teal line; red crosses show all 12 failed identity checks at zero overlap). **C**. Horizontal forest plot of donor-level case-control contrasts on logged finite-sample Simpson concentration (Δ log_10_ *p*_*C*2_, HC3 robust 95% confidence intervals adjusted for log_10_ productive templates, non-productive fraction, and sex) in Rawat (*n* = 488 full; *n* = 314 overlap-restricted; controls 11.8 years older than cases) and Karakus (*n* = 447 full; *n* = 371 overlap-restricted; age-aligned) across four age specifications, with exact estimates listed on the right.

Second, 15.8% (12 of 76) of candidate longitudinal COVID-19 patient pairs in ImmuneCODE shared zero of their largest 500 DNA rearrangements (Figure 5B) ^47^. Nucleotide overlap cleanly separated verified same-donor pairs (median Jaccard 0.475) from cross-patient mismatches concentrated in NIH/NIAID and DLS. Inconsistent singleton filtering and large shares of non-productive rearrangements further compounded repository comparability risks (Supplementary Table 10).

Third, demographic age imbalance can confound case-control clonality studies. We modeled logged finite-sample Simpson concentration across 935 blood repertoires from two type 1 diabetes (T1D) cohorts—Rawat (established cases vs. controls ^38^) and Karakus (new-onset pediatric cases vs. controls^43^)—adjusting for sequencing depth, non-productive fraction, and sex (Figure 5C and Supplementary Table 10). In Rawat, where controls were 11.8 years older than cases, omitting age produced a large apparent deficit (*−*0.461 log units). Restricting to the shared age range and adjusting for age shrank that contrast to near zero (*−*0.031), consistent with Rawat et al.^38^ and Mitchell et al. ^37^. In age-aligned Karakus, lower concentration persisted across every age-adjustment model (*−*0.279 log units). Together, our depth, dilution, and curation checks define the practical operating regime for single-snapshot prioritization and help avoid identifiable confounding biases in cross-cohort diversity comparisons.

## Discussion

In a single post-exposure blood draw, lifelong immunological history reshapes peripheral T-cell repertoires in a way that systematically misleads raw abundance ranking. Chronic memory expansions—strongly linked to CMV seropositivity and aging—crowd the largest blood ranks and push newly expanding antigen-specific waves into intermediate frequencies. As a result, ranking a single post-exposure snapshot by abundance alone consistently favors pre-existing non-expanding clones over newly recruited effectors across both adult and young vaccinee cohorts. By pairing an unsupervised estimate of how steeply each donor’s largest clones taper off (*α̂*_*R*_) with background-calibrated sequence convergence, DecrowdTCR down-weights solitary top-ranked clones when upper-tail crowding is heavy. Together, our three analytical results (proved as Propositions 1–3 in Supplementary Note 1) establish governing principles for single-snapshot TCR analysis. Equation 2 explains why acute responder log-odds peak below the largest blood clones. Our Poisson depth bound shows why convergent-wave detection collapses quadratically below bulk sequencing depths, and Equation 5 explains why diverse acute waves frequently dilute global Simpson concentration.

Our head-to-head benchmarks clarify how DecrowdTCR complements existing single-snapshot TCR tools. Neighborhood-enrichment tools such as ALICE and TCRNET detect local amino-acid clusters^29,33^, and recent benchmarks (TCRgrapher) indicate they outperform generic clustering tools such as GLIPH2 and tcrdist3 for specificity enrichment^27^. On Pogorelyy day-15 snapshots, DecrowdTCR decisively outperformed the full-repertoire ALICE pipeline at both fixed rank cutoffs and matched candidate counts at ALICE’s standard significance cutoff (*q <* 0.001). Restricting both methods to DecrowdTCR’s top-1,500 *z*_core_ shortlist, however, flipped the ordering (95 and 97 top-25 hits for ALICE Basic and Abundance vs. 87 for DecrowdTCR). The ordering therefore depended on candidate selection, and combining reference-standardized candidate screening with recombination-calibrated (*P*_gen_) neighborhood scoring is a natural next step. Rare-anomaly tools such as TCR-RADAR^28^ target rare sequence anomalies including singletons (*c*_*i*_ = 1) in deep libraries, complementing our focus on expanded clones (*c*_*i*_ *≥* 2). Both approaches also complement unsupervised specificity benchmarks and supervised TCR–epitope predictors, which still struggle on unseen targets ^35,36^.

Across 64 external SARS-CoV-2 patients, nested component testing shows that turning Equation 2 into a sign-constrained Bayesian log-odds score delivers consistent gains over raw abundance (*P ≤* 0.0019 across all three clone definitions at top 25) and donor-tail abundance alone (B_donor_, *P* ≤ 0.0372 at top 25; primary top 50, *P* = 0.180). Holding sequence marks fixed, donor-specific 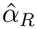 yielded a positive but non-significant two-sided increment over constant 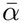 (C_const_: +23 hits at top 25, *P* = 0.151; +47 hits at top 50, *P* = 0.0826). By contrast, fixed 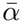 slightly led in the smaller yellow-fever development set. Thus, both crowding-aware variants improved reliably over raw abundance, whereas the direct external contrast between donor-specific 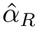 and fixed 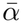 remained inconclusive. Fitting acute burst parameters once on labeled vaccination data also avoids single-sample mixture fitting (expectation–maximization), which can struggle in shallow clinical draws where pre-existing convergent clusters outnumber sampled acute responders (Supplementary Note 1, Proposition 2).

At the population scale, our healthy atlas, Emerson CMV validation, and T1D reanalysis link single-snapshot crowding directly to recent reports of herpesvirus-associated TCR remodeling^7,9–11^ and concealed intratumoral clonal turnover^52^. Lange et al. ^11^ documented nonlinear diversity loss influenced by CMV and sex across 5,850 donors, and Pedersen et al. ^52^ showed that stable global diversity can hide active tumor-clone turnover. Here, CMV seropositivity was associated with +0.512 log_10_ units higher Ω(*R*) (3.25-fold linear scale; 1.58-fold top-25 share). Adjusting for serostatus also reduced the cross-sectional age slope nearly in half, anchoring Ω(*R*) to biological memory inflation. Meanwhile, Equation 5 and its overlapping-baseline extension (Supplementary Note 1, deriving the dilution condition when responders already exist at baseline) explain why polyclonal bursts routinely lower global Simpson concentration. Separately, our T1D reanalysis shows why age-imbalanced case-control clonality comparisons should match shared age ranges and adjust for sequencing depth and non-productive fraction, with CMV serostatus representing a natural additional covariate when measured.

Our theoretical and empirical boundaries translate directly into study-design and repository curation rules. Under our Poisson depth bound (Supplementary Note 1, Proposition 2), conditional on observing a primary clone, detecting at least two molecules from either of two secondary convergent lineages at *f*_sec_ = 3 *×* 10^*−*5^ reaches 50% probability at 35,933 molecules. Across *f*_sec_ *∈* [10^*−*5^, 10^*−*4^], that threshold spans roughly 10^4^–10^5^ molecules. Empirically, within-donor downsampling showed a steep rise in sequence-based ranking gains once bulk depth reached 5 *×* 10^4^ molecules. In shallower single-cell biopsies—such as the descriptive Eberhardt HPV TIL biopsies—pairing TCR calls with transcriptomic markers supplies valuable independent signal. Informative markers include tumor reactivity (*CXCL13*, a chemokine enriched in tumor-reactive T cells), proliferation (*MKI67* ), and activation (*HLA-DR*/*CD38* )^4,20,51^, alongside clones shared across tumor and matched tissues ^53,54^. Across public Adaptive Immune Receptor Repertoire (AIRR) Data Commons repositories ^39,40^, four curation steps stabilize multi-cohort benchmarks. Investigators should merge V-gene paralogs (using Omer et al. germline sets ^45^ when fine V-gene resolution matters, or V-subfamily pooling across short-read assays) and compute crowding shares over the top *K* non-singleton clones afterward. They should also filter non-productive rearrangements while keeping their fraction as a regression covariate, and verify same-donor DNA overlap across longitudinal draws.

### Limitations of the study

Several boundaries define the scope of single-snapshot crowding adjustment. First, deep resting UMI-RNA repertoires already harbor convergent memory clusters, preventing repertoire-wide burst totals from serving as standalone infection screens. DecrowdTCR is therefore suited for prioritizing clones within clinically indicated post-exposure, post-vaccination, or tumor draws rather than population-wide diagnosis ^5^. Second, although Ω(*R*) tracks CMV serostatus and age across donors, bulk clone counts cannot prove an unlabeled clone’s antigen specificity, and reference standardization requires assay-matched unstimulated control pools. Third, 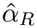 and Ω(*R*) correlate only modestly because they summarize different upper-tail features. Applying Equation 2 on pooled standardized *z*_core_ is also a working approximation. Specifically, 9 of 64 external patients had 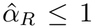, outside the finite-mean *α >* 1 regime of the idealized Pareto frequency model (though the quadratic log-odds formula remains finite). Fourth, secondary re-expansion of a solitary pre-existing top-ranked clone without convergent neighbors—such as during booster vaccination or latent viral reactivation—can be down-ranked when a donor’s fitted tail 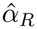 is heavy.

Three additional study-design and assay boundaries also apply. First, our donor S1 2-year NS4b-dextramer enrichment check used day-15 replicate-2 PBMC as its denominator because matched 2-year unsorted PBMC was unavailable. Because unnormalized sorted presence (*≥* 1 or *≥* 2 dextramer molecules and *≥* 3 FACS molecules) favored abundance, S1 sorting gains are specific to fold-enrichment endpoints.

Second, earlier development analyses evaluated prior models on these public SARS-CoV-2 cohorts, and ImmuneCODE longitudinal pairing relied on relative collection, enrollment, or visit timestamps rather than verified symptom-onset dates. Our external test is therefore a fixed-parameter cross-pathogen benchmark rather than an unseen prospective clinical cohort. Finally, DecrowdTCR analyzes unpaired *TRB* sequences and omits paired TCR*αβ* structure. Integrating single-snapshot prioritization with three-dimensional TCR–peptide–HLA (pHLA) structural specificity scoring^55^, denominator-normalized epitope hierarchies ^56^, and depth-equalized cross-compartment repertoire comparisons^57^ is a natural next step.

## Resource availability

### Lead contact

Further information and requests for computational resources should be directed to and will be fulfilled by the lead contact, Amir Asiaee.

### Materials availability

This study did not generate new unique biological reagents.

### Data and code availability

All sequencing repertoires analyzed in this study are publicly available without institutional restriction: Pogorelyy yellow fever twin UMI-RNA raw reads and sorted effector/dextramer runs (SRR7958117, SRR7958119) in NCBI BioProject PRJNA493983 ^2^; DeWitt adult yellow fever ImmunoSEQ repertoires via the AIRR Data Commons at VDJServer (dewitt-2015-jvi) ^1,40^; Minervina longitudinal COVID-19 repertoires and epitope tables as linked in ref. 3; Emerson healthy donor repertoires and CMV serostatus metadata via VDJServer (emerson-2017-natgen, dataset DOI:10.21417/B7001Z) ^10^; ImmuneCODE longitudinal COVID-19 cohorts (ISB, NIH/NIAID, DLS, HUniv12Oct) and MIRA specificity tables via the AIRR Data Commons COVID-19 repositories (covid19-1.ireceptor.org to covid19-4.ireceptor.org) ^39,47,49^; Rawat (IR-T1D-000004 on t1d-3.ireceptor.org) ^38^, Karakus (IR-T1D-000005 on t1d-2.ireceptor.org) ^43^, and Mitchell (DOI:10.21417/AMM2022JCII on t1d-1.ireceptor.org) ^37^ T1D and healthy control cohorts via iReceptor; Eberhardt HPV^+^ HNSCC single-cell TIL repertoires via the AIRR Data Commons^4^; and curated viral TCR specificities via VDJdb^48^. The installable DecrowdTCR Python package and command-line interface, mirroring installable R package, invariant unit test suites, nested ablation and construct-validation scripts, frozen model checkpoints, figure-generation pipeline, and R Markdown walkthrough suite are available at https://github.com/AsiaeeLab/decrowd-tcr. Software versions used: Python 3.10.12, NumPy 1.21.5, SciPy 1.15.2, pandas 1.5.3, Matplotlib 3.7.1, MIGEC 1.2.9, and OLGA 1.3.0.

## Acknowledgments

We thank investigators across the AIRR Community, VDJServer, iReceptor, Adaptive Biotechnologies ImmuneCODE, and the primary cohort studies who deposited open rearrangement-level TCR sequencing data.

## Author contributions

A.A. and K.R.C. conceived the study and designed the statistical and measurement framework. A.A. developed the mathematical theory, implemented DecrowdTCR and the repository canonicalization audits, performed the multi-cohort analyses, and wrote the manuscript. P.B. contributed to statistical validation and manuscript revision. K.R.C. supervised the methodological design and critically revised the manuscript. All authors approved the final manuscript.

## STAR Methods

### Experimental model and study participant details

All public human *TRB* cohorts were accessed openly from the federated Adaptive Immune Receptor Repertoire (AIRR) Data Commons^39,40^, the European Nucleotide Archive / Amazon Web Services (AWS) Sequence Read Archive (SRA) Open Data mirror, and published Zenodo/GitHub repositories:

#### 1. Lifespan Dominant-Clone Concentration Atlas (*n* = 560 repertoires, 485 unique donors), CMV Construct Cohort (*n* = 125), and Multi-Year Dominant-Clone Stability (16 donors, 61 serial draws)

Healthy blood control repertoires with recorded donor ages were assembled from three type 1 diabetes (T1D) network cohorts—Rawat cohort 1 (IR-T1D-000004 on t1d-3.ireceptor.org, *n* = 188 autoantibody-negative controls, ages 2.7–67.6 years) ^38^, Karakus (IR-T1D-000005 on t1d-2.ireceptor.org, *n* = 147 controls, ages 1.2–17.9 years) ^43^, and Mitchell (DOI:10.21417/AMM2022JCII on t1d-1.ireceptor.org, *n* = 100 buffy-coat gDNA repertoires from 25 longitudinal controls, ages 0.7–19.8 years) ^37^. These were paired with the age-stratified Emerson cohort (emerson-2017-natgen on vdjserver.org, *n* = 125 gDNA repertoires targeting 85 donors aged *≥* 45 and 40 aged *<* 45, ages 1.0–74.0 years including four participants under 18; 59 CMV-positive and 66 CMV-negative from VDJServer disease-state metadata) ^10^. Longitudinal stability of dominant-clone concentration Ω(*R*) (defined below) was quantified in the separate Karakus unrelated-control serial arm (16 healthy adolescents aged 13.1–18.9 years at first draw, 61 serial draws over 0.39–3.98 years, median interval 1.75 years; sensitivity excluding three probable donor aliases overlapping the cross-sectional atlas left *n* = 13, Spearman *r* = 0.857, *P* = 1.81 *×* 10^*−*4^).

#### 2. Pogorelyy Yellow Fever Twin Cohort (*n* = 6 young UMI-RNA vaccinees and donor S1 sorts)

Raw UMI cDNA reads from BioProject PRJNA493983 ^2^ for three monozygotic twin pairs (donors P1, P2, Q1, Q2, S1, S2; ages 20–23 years) across day *−*7, day 0, and day 15 biological replicates were assembled via MIGEC 1.2.9^41^. Day-15 replicate 1 served as the single snapshot, while primary longitudinal responder truth used the noisy-beta-binomial expansion model^2^ (posterior non-expansion probability *<* 0.05 and posterior median fold change *>* 32, with day-0 replicate 1 in noise-model fitting and stationary negatives defined by posterior non-expansion probability *≥* 0.95). All 6, 601 primary longitudinal positives also satisfied day-15 replicate-2 count *≥* 8; a sensitivity threshold at *>* 16-fold with count *≥* 8 gave 6, 898 positives and identical top-25 Model D (DecrowdTCR) hits (87*/*150). For donor S1, raw SRA runs SRR7958117 (contemporaneous day-15 CD8^+^HLA-DR^+^CD38^+^ FACS sort) and SRR7958119 (2-year post-vaccination HLA-A^*∗*^02 : 01 NS4b-dextramer sort) were assembled identically via MIGEC 1.2.9. Orthogonal enrichment positives required sorted frequency *≥* 5.0*×* unsorted PBMC frequency (evaluated against both independent day-15 replicate 2 PBMC and snapshot replicate 1 PBMC) with molecule count *≥* 1 for dextramer or *≥* 3 for FACS. We also evaluated pure denominator-free sorted presence ( *≥* 1, *≥* 2, and *≥* 3 molecules for dextramer; *≥* 3 for FACS) and curated VDJdb yellow-fever matches.

#### 3. DeWitt Adult Yellow Fever Cohort (*n* = 9 gDNA vaccinees, dual ground-truth tracks)

All 36 matched day-0 and day-14 unsorted PBMC, day-0 memory, and day-14 sorted CD38^+^HLA-DR^+^CD8^+^ ImmunoSEQ gDNA repertoires for donors Subject01–Subject09 were retrieved from VDJServer (dewitt-2015-jvi) ^1^. Unsorted day-14 PBMC was scored against two truth tracks: longitudinal + effector truth (day-14 sorted effector count *c*_*a*_ *≥* 3, raw sorted frequency *f*_*a*_ *≥* 5 *×* 10^*−*5^, and *f*_*a*_ *≥* 8.0 max *{ f*_PBMC,0_, *f*_Mem,0_ *}*, where *f*_PBMC,*t*_ and *f*_Mem,0_ denote unsorted PBMC frequency at day *t* and day-0 memory frequency) and baseline-free same-day FACS enrichment (*c*_*a*_ *≥* 3 and *f*_*a*_ *≥* 5.0*f*_PBMC,14_ without day-0 counts; denominator-free FACS presence *c*_*a*_ *≥* 3 reported alongside in Supplementary Table 11).

#### 4. Minervina Longitudinal Adult COVID-19 Cohort (*n* = 2 UMI-RNA donors)

Pre-pandemic 2018 and 2019 PBMC repertoires and replicate day-15 post-symptom-onset UMI-RNA libraries for adult donors M and W came from Minervina et al. ^3^. Replicate F1 was scored as the single snapshot; positives required replicate F2 count *≥* 8 and *≥* 16-fold expansion over max(*f*_2018_, *f*_2019_, 0.5*/N*_2019_) (using 2018 and 2019 baseline frequencies and 2019 total UMI depth *N*_2019_; polyclonal dilution wave partitioning used the 2019 baseline). Clean CDR3*β* amino-acid database overlap was checked against Adaptive MIRA alone (821 sequences) ^47^ and the clean 5, 286-sequence union combining MIRA with epitope-annotated SARS-CoV-2 peptide–MHC (pMHC) dextramer sorts (4, 469 sequences, 4 in common, excluding Minervina Table S3 contracting clones)^3^.

#### 5. Multi-Center Longitudinal COVID-19 Cohorts in ImmuneCODE (*n* = 64 pairs passing the Jaccard identity check; 62 evaluable gDNA patients across 4 sites)

Candidate multi-timepoint patients with *≥* 2,500 non-singleton templates and *≥* 400 non-singleton clonotypes were identified across four ImmuneCODE gDNA sites ^47^: ISB INCOV^49^, NIH/NIAID, Discovery Life Sciences (DLS), and Hospital Universitario 12 de Octubre (HUniv). Requiring nucleotide Jaccard overlap *≥* 0.02 among the top 500 clonotypes rejected 12 mismatches among 76 candidate pairs (zero Jaccard overlap). Among 64 verified pairs, 62 held *≥* 3 responders across the four sites (ISB *n* = 27, NIH *n* = 12, DLS *n* = 18, HUniv *n* = 5), comprising 55 expanding pairs and 7 contracting pairs. Pair selection resolved draw times from relative collection, diagnosis, or enrollment fields, or visit-name imputations (1, 10, and 65 days for acute, subacute, and convalescent visits; 12 expanding pairs used visit-name imputations for both draws), capping the later expanding draw at day 35 post-onset/enrollment. Among the 62 evaluated pairs, 35 lacked usable symptom-onset dates at both draws and 27 had identical onset values across both records. Expanding positives required *≥* 8*×* core fold-change over the earlier draw via max(*c*_ref_, 1.5)*/D*_core,ref_ (reference clone count *c*_ref_ and reference core denominator *D*_core,ref_, defined below) and count *≥* 8; contracting positives (7 pairs, where the reference draw is the later convalescent sample) required *≥* 6*×* and count *≥* 8. The two remaining Jaccard-passing pairs (one in ISB, one in NIH) held *<* 3 responders and were included in the 66-donor external sensitivity check (64 Jaccard-passing ImmuneCODE pairs plus both Minervina donors).

#### 6. Eberhardt HPV^+^ Head and Neck Squamous Cell Carcinoma (HNSCC) Single-Cell TIL Biopsies (*n* = 6 paired biopsies from 3 patients)

Single-cell rearrangements from sorted PD-1^+^CD8^+^ tumor-infiltrating lymphocytes (TILs) and autologous human papillomavirus (HPV) pMHC-tetramer-sorted CD8^+^ TILs across primary tumors and metastatic lymph nodes (donors HPV7, HPV34, HPV51; *N* = 2,210–7,576 unique *TRB* cells) were obtained from Eberhardt et al. ^4^ and calibrated via leave-one-patient-out across the remaining patients’ biopsies. Because raw Eberhardt files lack a productivity annotation column, the primary rule retained the first valid *TRB* rearrangement per cell barcode, with a sensitivity analysis excluding barcodes carrying multiple distinct valid *TRB* sequences (106 and 103 barcodes in HPV34 biopsies; Supplementary Table 7).

Baseline-free HPV-tetramer positives required tetramer cell count *≥* 2 and *≥* 2.5-fold enrichment over unsorted PD-1^+^ TIL frequency (alongside pure denominator-free tetramer presence count *≥* 2).

### Method details

#### Paralog-canonical clonotype standardization and dominant-clone concentration Ω(*R*)

All repertoire tables were processed through a deterministic canonicalization pipeline prior to feature extraction or label matching. Rearrangement records were restricted to productive entries where productivity flags were populated (Emerson, ImmuneCODE, Rawat, Karakus, Mitchell), amino-acid CDR3 strings free of stop codons or ambiguous residues (length *≥* 6 in nucleotide-backed cohorts), and in-frame nucleotide CDR3 sequences composed strictly of A, C, G, and T bases whenever available. Allele suffixes and multi-call delimiters were stripped from IMGT (International ImMunoGeneTics) gene calls. Our primary pipeline collapsed *TRBV* annotations to canonical IMGT subfamily prefixes; in clone-unit sensitivity analyses we evaluated exact nucleotide, V-gene, and J-gene keys and Omer et al. indistinguishable germline V-gene sets (*TRBV6-2* /*TRBV6-3, TRBV12-3* /*TRBV12-4, TRBV3-1* /*TRBV3-2*, and *TRBV6-5* /*TRBV6-6* )^45^. Counts were aggregated within unique combinations of nucleotide CDR3, amino-acid CDR3, V unit, and J gene across all nucleotide-populated cohorts (noting that upstream AIRR Data Commons queries for Emerson and ImmuneCODE pre-filtered raw rows to counts *≥* 2). In the three cross-sectional T1D cohorts (Rawat, Karakus, Mitchell), where nucleotide junction strings were unpopulated, counts were aggregated by amino-acid CDR3, V unit, and J gene.

Because public deposits vary in retaining singleton (*c*_*i*_ = 1) rows, all cross-sample abundance features and concentration summaries operated exclusively on the *M*_*c≥*2_ non-singleton canonical clonotypes (*c*_*i*_ *≥* 2) sorted descending by count 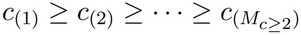. Using core denominator 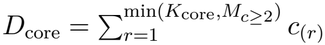 (*K*_core_ = 1,000 for bulk repertoires; *K*_core_ = 250 for single-cell TIL biopsies; undefined if *M*_*c≥*2_ = 0), normalized core clone share is 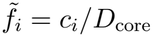, and dominant-clone concentration is

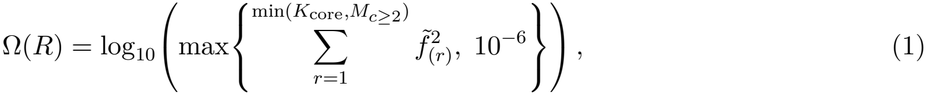

paired with top-25 core clonal share 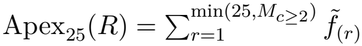 . Automated unit tests verified numerical agreement within 10^*−*12^ on summary concentration metrics whether or not singletons were retained after canonicalization.

#### Error-filtered clonal waves, unstimulated null calibration, nested ablation models, and DecrowdTCR estimation

Within each snapshot’s non-singleton canonical clonotypes (*c*_*i*_ *≥* 2), two intra-snapshot polyclonal wave statistics were computed (using natural logarithms ln unless log_10_ is written explicitly):

1. **Error-filtered synonymous V(D)J convergence (***S*_*i*_): Grouping by amino-acid CDR3 and canonical V unit and summing counts per distinct nucleotide sequence, groups containing only a single distinct nucleotide sequence received *S*_*i*_ = 0. For groups with *≥* 2 distinct nucleotide sequences, let nt_dom_ denote the highest-count nucleotide sequence (breaking ties lexicographically) with count *c*_dom_. Each secondary lineage (nt ≠ nt_dom_) counted toward the number of independent rearrangements *n*_indep_ if nucleotide Hamming distance satisfied *d*_*H*_(nt, nt_dom_) *≥* 2 with *c ≥* 2, or *d*_*H*_ = 1 with *c ≥* max(5, 0.05 *c*_dom_), setting *S*_*i*_ = ln(1 + *n*_indep_).
2. **Interior single-mismatch amino-acid neighbor mass (***M*_*i*_): For CDR3*β* lengths 8 *≤ L ≤* 24, let *N*_1_(*i*) denote the set of distinct non-singleton amino-acid clonotypes sharing V unit and length *L* that differ from clone *i* at exactly one interior position (excluding the first and last residues). Aggregating neighbor counts with weight log_10_(1 + *c*_*j*_) yields 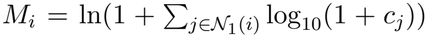 (and *M*_*i*_ = 0 outside 8 *≤ L ≤* 24).

To prevent high-*P*_gen_ public naive sequences from receiving spurious wave credit^18,29^, expected unstimulated rates 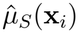 and 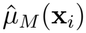 were fitted on unstimulated repertoires from non-overlapping donors via ridge regression (*λ* = 10^*−*3^, unpenalized intercept) on covariate vector 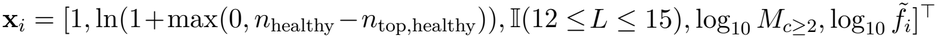 . Here, *n*_healthy_ and *n*_top,healthy_ denote donor incidence and top-200 donor incidence in a 335-donor healthy index (Rawat and Karakus controls, disjoint from viral benchmarks). Within the 12 yellow-fever development cross-validation folds (three Pogorelyy twin-family folds and nine DeWitt day-0 donor folds), baseline calibration, neighborhood residuals, standardized core abundance *z*_core_ (defined below), and candidate-shortlist membership were recomputed strictly inside each outer fold so held-out baseline libraries never entered training features. Specifically, each remaining same-assay Pogorelyy training donor used eight baseline libraries (excluding both its own pair and the held-out pair), each remaining same-assay DeWitt training donor used seven day-0 libraries (excluding itself and the held-out donor), and the independent assay retained its own baseline calibration (84 unique fold- and donor-specific reference panels per clonotype definition). Held-out queries used the remaining 16 Pogorelyy or eight DeWitt baseline libraries; external Minervina donors used pooled Pogorelyy pre-exposure RNA, and ImmuneCODE patients used 60 disjoint Emerson healthy gDNA repertoires. Null-subtracted excesses are 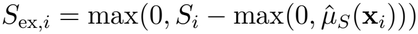 and 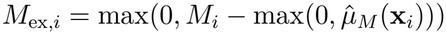 (summarized visually in Figure 1A as *W*_excess,*i*_ = *S*_ex,*i*_ + 0.7 *M*_ex,*i*_, while DecrowdTCR fits separate weights on *S*_ex,*i*_ and *M*_ex,*i*_ below).

Within each unstimulated canonical V-unit *v*, J-gene *j*, and CDR3*β*-length *L* stratum, let (*µ*_*v,j,L*_, *σ*_*v,j,L*_) denote the reference mean and s.d. of log_10_ 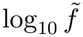 (backing off to V-unit/length then global when stratum count *<* 30, with s.d. floors of 0.18 for strata and 0.20 globally), giving standardized core abundance 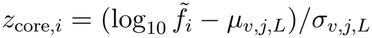 . To formalize why a heavy-tailed memory background shifts the optimal responder window below the repertoire apex, we model stationary memory clones above a core cutoff *f*_min_ with a Pareto power-law density *p*_0_(*f* |*α*) ∝ *f* ^*−*(*α*+1)^ (*α >* 1)^46^ and acute responder natural log-frequency *X* = ln *f* as normal with mean *µ*_1_ and variance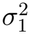 . Above *x*_min_ = ln *f*_min_, the responder-to-background log-odds trace a downward parabola (Supplementary Note 1, Proposition 1):

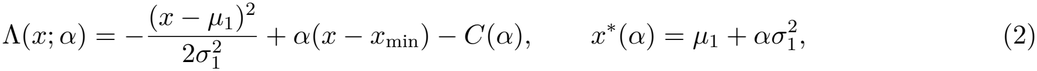

where *C*(*α*) collects normalizing and prior constants and Λ(*x*; *α*) peaks at *x*^*∗*^(*α*), while the expected maximum across *n*_bg_ independent background clones rises as 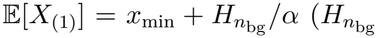 harmonic number). DecrowdTCR translates Equation 2 directly into a single-sample Bayesian log-odds score over each repertoire’s candidate set *C*_*R*_ consisting of up to the top *K* = 1,500 canonical clonotypes ordered by *z*_core_ (with entry cutoff 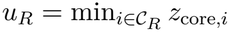 ). First, because a power-law frequency tail maps to an exponential tail on log abundance, each query repertoire’s upper-tail decay index is estimated unsupervised by the exact exponential maximum-likelihood estimator 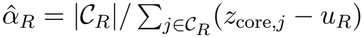 . For the self-inclusion control, we compute the leave-clone-out index 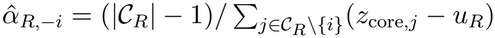 . Second, acute responder burst location and scale 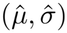 are estimated once on yellow-fever training folds by left-truncated normal maximum a posteriori estimation on *z*_core_ *≥ u*_*R*_ with equal total weight per training donor (donor-balanced) under a flat prior on *µ* and a canonical unit-normal scale prior ln *σ ∼ N* (0, 1). On the pooled yellow-fever V-subfamily fit, this yields strictly interior estimates 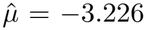 and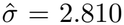, with training median 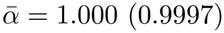 . Together, these define the exact crowding-adjusted abundance log-likelihood ratio:

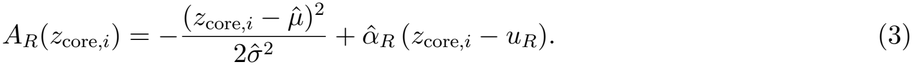

Third, define naive healthy sharing *n*_naive,*i*_ = max(0, *n*_healthy,*i*_ *− n*_top,healthy,*i*_), chronic hits *H*_chron,*i*_ = ln(1 + *n*_top,healthy,*i*_), and non-canonical CDR3 outlier indicator *O*_*i*_ = 1*−* I (starts with C, ends with F/W, 11 *≤ L ≤* 16). We assemble the eight-dimensional sequence-mark feature vector **m**_*i*_ = [I(*S*_ex,*i*_ *>* 0), *S*_ex,*i*_, I(*M*_ex,*i*_ *>* 0), *M*_ex,*i*_, I(*S*_ex,*i*_ *>* 0 *∧ M*_ex,*i*_ *>* 0), *H*_chron,*i*_, ln(1 + *n*_naive,*i*_), *O*_*i*_]^*⊤*^. *For ev*ery training donor, we median-center the abundance offset *A*_*R*_(*z*_core,*i*_) across the full donor shortlist before selecting labeled rows, assign equal total logistic weight per training donor scaled to total weight 2, 000, and standardize each coordinate of **m**_*i*_ across labeled training rows using unweighted population s.d. (floored at 10^*−*5^; denoted 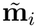 ). We fit *L*_2_-regularized (*λ*_2_ = 10.0, unpenalized intercept) logistic regression with fixed offset *A*_*R*_(*z*_core,*i*_) via L-BFGS-B enforcing all biophysical sign constraints in both pooled and outer folds (*β*_*1*_, …, *β*_*5*_ *≥* 0 for convergent wave features; *β*_*6*_, *β*_*7*_, *β*_*8*_ *≤* 0 for chronic/public/non-canonical penalties). On the pooled subfamily fit, 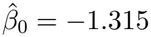 and the non-zero sequence-mark weights are 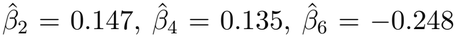, and 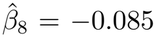, while 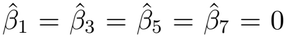 (hitting zero in 5, 11, 12, and 12 of the 12 outer folds, respectively). Omitting repertoire-level additive constants ( 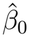 and the per-donor median shift) that do not affect within-repertoire ranking, the resulting single-sample DecrowdTCR score is

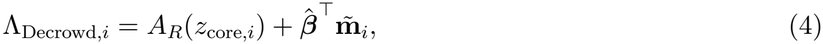

with test clonotypes ranked by descending Λ_Decrowd,*i*_, breaking ties by descending core frequency and ascending canonical key. In the nested ablation, Model A (A_abund_) used raw core abundance, Model A^+^ (reference-standardized, A_refstd_) used *z*_core_, Model A_const_ used the unmarked Equation 2 abundance curve with constant 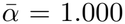, and Model B_donor_ used the unmarked Equation 2 abundance curve with each donor’s own 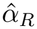. Model C (C_const_) combined the primary fitted sequence marks with constant 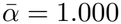 (alongside a separately refitted constant-offset control and a donor-shuffled 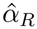 control averaging 2,000 within-cohort permutations), whereas Model D (D_prop1_) used each donor’s own 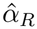 (plus leave-clone-out D_loo_). ALICE baselines used exact OLGA 1.3.0^31^ human *TRB P*_gen_ probabilities following Pogorelyy et al. ^29^ (evaluated across the 1, 810 of 4, 428 OLGA-supported donor/V/J strata selected by upstream response-label files), tested on the full mapped repertoire (default full-repertoire pipeline), on the shared top-1,500 *z*_core_ shortlist with identical tie-breaking, and at ALICE’s native Benjamini–Hochberg *q <* 0.001 call budgets (amino-acid neighborhood degree *>* 2).

### Quantification and statistical analysis

Complete proofs of Supplementary Propositions 1–3, the boundary counterexample, and the overlapping-support dilution generalization are given in Supplementary Note 1. Briefly, for quadratic depth scaling (Supplementary Note 1, Proposition 2), drawing *N* productive molecules as independent Poisson counts *C*_*m*_ *∼* Poisson(*Nf*_*m*_) across *M* secondary convergent lineages (*m* = 2, …, *M* + 1, *f*_max_ = max_*m*_ *f*_*m*_) conditional on an observed primary clone yields non-singleton detection probability 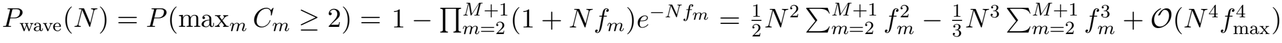 For polyclonal dilution (Supplementary Note 1, Proposition 3), when a disjoint responder wave *W* of relative size Δ *>* 0 and internal Simpson concentration 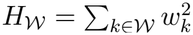 enters a background repertoire of Simpson concentration 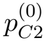, post-influx concentration 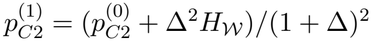 drops 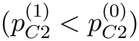 if and only if

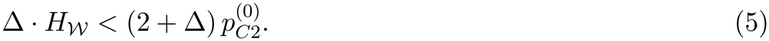

For empirical reference-tail rank evaluation^50^, each repertoire was summarized by the repertoire-level convergent burst score 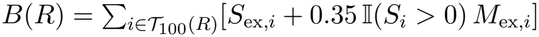 over the set *T*_100_(*R*) of top 100 clones ordered by descending *z*_core,*i*_ among *z*_core,*i*_ *≥* 1.8 and *H*_chron,*i*_ = 0. Its empirical reference-tail *P* value was computed as 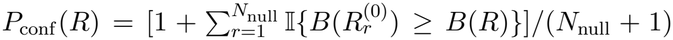 over *N*_*null*_ control repertoires 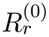 —specifically the remaining 65 disjoint Emerson healthy donors (disjoint from the 60-donor calibration pool) for gDNA and held-out pre-exposure libraries for UMI-RNA. Construct-validity regressions in Emerson (*n* = 125) modeled Ω(*R*) and log_10_ Apex_25_(*R*) via ordinary least squares (OLS) with HC3 heteroskedasticity-consistent standard errors on CMV serostatus, age, sex, and log_10_(templates). Donor-level T1D case-control regressions used one row per unique subject: Rawat (*n* = 488), Karakus (*n* = 447), and Mitchell (*n* = 196 of 197 fitted after excluding one five-template case with zero Simpson concentration; Supplementary Table 10). Each model regressed log_10_ *p*_*C*2_—computed from the unbiased finite-sample Simpson estimator *p*_*C*2_ =Σ_*i*_ *c*_*i*_(*c*_*i*_ − 1)*/*[*N* (*N* − 1)] over total productive count *N* = Σ_*i*_ *c*_*i*_—via OLS with HC3 standard errors, adjusting for log_10_(productive templates), non-productive row fraction, sex, and linear age, quadratic age, or linear age restricted to the 5th–95th percentile of overlapping ages.

Labeled-hit yield at rank budget *k ∈ {*25, 50, 100, 200*}* is 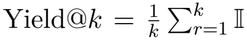 (responder_(*r*)_).For Ω(*R*)tertile comparisons across donors, we report absolute percentage-point (pp) gain, unsmoothed pooled hit ratios (total D hits / total A hits), +1-hit (+4 pp) smoothed per-donor ratios, and +1-pp smoothed per-donor ratios (Supplementary Table 6). Multi-cohort paired comparisons used two-sided paired Wilcoxon signed-rank tests on cluster sums of exact integer hit differences across independent clusters (64 external, 12 yellow-fever twin-family/donor clusters, and 76 pooled clusters), dropping zero differences and assigning average ranks to ties. The 15 yellow-fever development donors (12 clusters) used exact sign enumeration, while the 64- and 76-cluster sets used a tie-corrected normal approximation without continuity correction (two-sided primary *P* and one-sided directional values in Supplementary Tables 6 and 11), paired with 95% percentile confidence intervals from 4,000 cluster-bootstrap resamples. Cross-sectional age and serial stability analyses used two-sided Spearman rank correlations and OLS regressions with cohort fixed effects and donor-clustered standard errors. No statistical method predetermined sample size; all public cohorts meeting minimum depth and autologous top-500 nucleotide Jaccard (*≥* 0.02) criteria were included. All reported summary statistics, hit counts, and paired-test results across all three clonotype definitions were independently reproduced in R.

## Declaration of generative AI and AI-assisted technologies in the writing process

During the preparation of this work, the authors used Gemini (Google) and Codex (OpenAI) in order to assist with code debugging, data visualization, and manuscript editing. After using these tools, the authors reviewed and edited the content as needed and take full responsibility for the content of the publication.

