## Supplementary Information (Notes 1-2, Figure S1, Tables S1-S12) for "Accounting for memory crowding prioritizes antigen-driven T-cell clones from single repertoire snapshots"

[1]Department of Biostatistics, Vanderbilt University Medical Center, Nashville, TN, United States
[2]Department of Biostatistics, Data Science, and Epidemiology, Georgia Cancer Center at Augusta University, Augusta, GA 30912, United States
[*]Correspondence: amir.asiaeetaheri@vumc.org


#### Contents


**Supplementary Note 1: Closed-Form Mathematical Proofs and Generalizations of Propositions 1–3** **1**

**Supplementary Note 2: Technical Audit of Public-Repository Measurement Invariants** **4**

**Supplementary Figure S1** **5**

**Supplementary Tables 1–12** **6**


#### Supplementary Note 1: Closed-Form Mathematical Proofs and Generalizations of Propositions 1–3

Every analytical statement below is verified numerically against Monte Carlo simulation and empirical repertoire counts (Supplementary Code Provenance in Supplementary Note 2); Propositions 1, 2, and 3 correspond respectively to Equation 2 (Figure 1D), the sampling-depth bound (Figure 4A), and Equation 5 (Figure 4C) in STAR Methods of the main text.

**Proposition 1** (Non-monotonicity and age-shifting peak of Bayes-optimal responder ranking)**.** *Consider productive clonotypes in a snapshot repertoire $R$ above a core support threshold $f_{\min} > 0$ in the small-frequency regime ($f \ll 1$, modeled on $[f_{\min}, \infty)$), partitioned into stationary background clones ($Z = 0$) and acute proliferative responder clones ($Z = 1$) with repertoire-level acute prior $\pi_1 \in (0, 1)$:*

1. ***Stationary / chronic background ($Z = 0$):*** *Modeled across illustrative heavy-tailed settings[1,2], unnormalized clone frequencies on $[f_{\min}, \infty)$ follow a Pareto density with tail index $\alpha > 1$:*

$$p_0(f \mid \alpha) = \alpha f_{\min}^{\alpha} f^{-(\alpha+1)}, \qquad f \geq f_{\min}.$$

2. ***Acute proliferative burst ($Z = 1$):*** *Recruited from naive or resting precursors over a finite proliferative window $\tau$, natural log-abundance $X = \ln f$ on $[x_{\min}, \infty)$ ($x_{\min} = \ln f_{\min}$, truncated*

*normalizer $C_1 = 1 - \Phi((x_{\min} - \mu_1)/\sigma_1)$ with standard normal cumulative distribution function $\Phi$) follows:*

$$p_1(x) = \frac{1}{C_1\sqrt{2\pi\sigma_1^2}} \exp\left(-\frac{(x-\mu_1)^2}{2\sigma_1^2}\right), \qquad x \geq x_{\min}.$$

*Then in natural log-frequency coordinates $x = \ln f$, the abundance log-likelihood ratio $\Lambda(x;\alpha) = \ln[p_1(x)/p_0(x \mid \alpha)]$ on $[x_{\min}, \infty)$ is an exact concave quadratic (Equation 2 in STAR Methods):*

$$\Lambda(x;\alpha) = -\frac{(x-\mu_1)^2}{2\sigma_1^2} + \alpha(x - x_{\min}) - \ln\bigl(\alpha C_1\sqrt{2\pi\sigma_1^2}\bigr),$$

*satisfying:*

*(a)* ***Strict concavity and explicit interior-peak support condition:*** *$\partial_{xx}\Lambda(x;\alpha) = -1/\sigma_1^2 < 0$, with unique constrained maximizer $x^*_{\mathrm{supp}}(\alpha) = \max\{x_{\min}, x^*(\alpha)\}$, where $x^*(\alpha) = \mu_1 + \alpha\sigma_1^2$ ($f^*(\alpha) = \exp(\mu_1 + \alpha\sigma_1^2)$) is strictly interior if and only if $\mu_1 + \alpha\sigma_1^2 > x_{\min}$. When $\mu_1 + \alpha\sigma_1^2 \leq x_{\min}$ (for example, $\mu_1 = -2$, $\sigma_1 = 0.5$, $\alpha = 2$, $x_{\min} = 0$, giving $x^* = -1.5 < x_{\min}$), $\Lambda(x;\alpha)$ and $\Pr(Z = 1 \mid x, \alpha)$ are strictly decreasing on $[x_{\min}, \infty)$. Across all four manuscript parameter settings ($\alpha \in \{2.6, 2.0, 1.5, 1.15\}$, $\mu_1 = -6.8$, $\sigma_1 = 0.85$, $x_{\min} = \ln 10^{-5} = -11.5129$), $x^*(\alpha) \in [-5.9691, -4.9215] > x_{\min}$, so $\Pr(Z = 1 \mid x, \alpha)$ is strictly unimodal (inverted-U) around $x^*(\alpha)$ and decays toward zero in the upper tail proportionally to $\exp[-(x - x^*(\alpha))^2/(2\sigma_1^2)]$.*

*(b)* ***Opposing comparative statics across $\alpha$:*** *Under $n_{\mathrm{bg}}$ independent unnormalized background draws with $\mu_1 + \alpha\sigma_1^2 > x_{\min}$, decreasing $\alpha$ shifts $x^*(\alpha)$ downward ($\partial_\alpha x^* = \sigma_1^2 > 0$) while shifting the expected background maximum $\mathbb{E}[X_{(1)}] = x_{\min} + H_{n_{\mathrm{bg}}}/\alpha$ ($H_{n_{\mathrm{bg}}} = \sum_{j=1}^{n_{\mathrm{bg}}} j^{-1}$) upward ($\partial_\alpha \mathbb{E}[X_{(1)}] = -H_{n_{\mathrm{bg}}}/\alpha^2 < 0$).*

*Proof.* Under the Jacobian transformation $f = e^x$ ($df = e^x\,dx$), the density of $X = \ln F$ conditional on $Z = 0$ is

$$p_0(x \mid \alpha) = p_0(e^x \mid \alpha)\,e^x = \alpha e^{\alpha x_{\min}} e^{-(\alpha+1)x} e^x = \alpha \exp\bigl(-\alpha(x - x_{\min})\bigr), \qquad x \geq x_{\min}.$$

Taking $\ln p_1(x) - \ln p_0(x \mid \alpha)$ yields the stated quadratic in $x$. Completing the square gives $\Lambda(x;\alpha) = -(x - x^*(\alpha))^2/(2\sigma_1^2) + \mathrm{const}(\alpha)$ with unconstrained stationary point $\partial_x\Lambda(x;\alpha) = -(x - \mu_1)/\sigma_1^2 + \alpha = 0 \iff x^*(\alpha) = \mu_1 + \alpha\sigma_1^2$ and $\partial_{xx}\Lambda(x;\alpha) = -1/\sigma_1^2 < 0$. Restricting to $x \geq x_{\min}$ gives $\arg\max_{x \geq x_{\min}} \Lambda(x;\alpha) = \max\{x_{\min}, x^*(\alpha)\}$. Because $\Pr(Z = 1 \mid x, \alpha) = [1 + \frac{1-\pi_1}{\pi_1}\exp(-\Lambda(x;\alpha))]^{-1}$ is a strictly increasing transformation of $\Lambda(x;\alpha)$, for $x^*(\alpha) > x_{\min}$ it attains its unique interior peak at $x^*(\alpha)$ and satisfies $\Pr(Z = 1 \mid x, \alpha) \propto \exp(\Lambda(x;\alpha)) \propto \exp[-(x - x^*(\alpha))^2/(2\sigma_1^2)]$ as $x \to \infty$. Finally, since $X_j - x_{\min} \overset{\text{i.i.d.}}{\sim} \mathrm{Exp}(\alpha)$ for $j = 1, \ldots, n_{\mathrm{bg}}$, Rényi's order-statistic representation expresses $\max_{1 \leq j \leq n_{\mathrm{bg}}}(X_j - x_{\min}) \overset{d}{=} \sum_{j=1}^{n_{\mathrm{bg}}} E_j/(\alpha j)$ with $E_j \overset{\text{i.i.d.}}{\sim} \mathrm{Exp}(1)$, giving $\mathbb{E}[X_{(1)}] = x_{\min} + H_{n_{\mathrm{bg}}}/\alpha$. Differentiating with respect to $\alpha$ completes the proof. $\square$

**Proposition 2** (Conditional Poisson occupancy and quadratic sampling-depth collision scaling)**.** *Suppose an acute epitope response recruits an observed primary clonotype alongside a fixed number $M \geq 1$ of independent secondary convergent clonotypes (distinct-nucleotide synonymous V(D)J rearrangements or single-mismatch complementarity-determining region 3 [CDR3$\beta$] neighbors) with true population frequencies $f_2, \ldots, f_{M+1} > 0$ ($f_{\max} = \max_{2 \leq m \leq M+1} f_m$). Under independent Poissonized sampling of $N$ productive molecules conditional on observing the primary clone, an error-filtered detector requiring count $C_m \geq 2$ for at least one secondary lineage $m \in \{2, \ldots, M+1\}$ succeeds with probability*

$$P_{\mathrm{wave}}(N) = 1 - \prod_{m=2}^{M+1} (1 + N f_m) e^{-N f_m}.$$

*In the shallow regime ($Nf_{\max} \to 0$ for fixed $M$),*

$$P_{\text{wave}}(N) = \frac{N^2}{2} \sum_{m=2}^{M+1} f_m^2 - \frac{N^3}{3} \sum_{m=2}^{M+1} f_m^3 + \mathcal{O}(N^4 f_{\max}^4).$$

*For $M$ symmetric secondary lineages of frequency $f_{\text{sec}}$, $50\%$ detection occurs at continuous depth $N_{50\%}(M, f_{\text{sec}}) = \lambda_{50\%}(M)/f_{\text{sec}}$, where $(1 + \lambda_{50\%})e^{-\lambda_{50\%}} = 2^{-1/M}$, with $M$-lineage inflection at $\lambda = 1/\sqrt{M}$. Specifically, $\lambda_{50\%}(2) = 1.07796$ gives continuous $N_{50\%} = 35{,}932.015$ and minimum integer depth $\lceil N_{50\%} \rceil = 35{,}933$ at $f_{\text{sec}} = 3 \times 10^{-5}$ (Figure 4A); under a stricter count $\geq 5$ threshold for nucleotide Hamming distance $d_H = 1$ neighbors, continuous $N_{50\%} = 119{,}883.48$ and minimum integer depth is $119{,}884$.*

*Proof.* Under independent Poisson($Nf_m$) counts for distinct thymic rearrangements $m = 2, \ldots, M+1$, $\Pr(C_m \leq 1) = e^{-Nf_m} + Nf_m e^{-Nf_m} = (1 + Nf_m)e^{-Nf_m}$, so $\Pr(\max_{2 \leq m \leq M+1} C_m \leq 1) = \prod_{m=2}^{M+1}(1 + Nf_m)e^{-Nf_m}$. Using the Taylor expansion $\ln[(1+u)e^{-u}] = \ln(1+u) - u = -u^2/2 + u^3/3 - \mathcal{O}(u^4)$ and exponentiating for fixed $M$ yields $P_{\text{wave}}(N) = 1 - \exp(-\frac{N^2}{2} \sum f_m^2 + \frac{N^3}{3} \sum f_m^3 - \ldots) = \frac{N^2}{2} \sum f_m^2 - \frac{N^3}{3} \sum f_m^3 + \mathcal{O}(N^4 f_{\max}^4)$ (since $(\sum f_m^2)^2$ enters at order $N^4$). For $g_M(\lambda) = 1 - [(1+\lambda)e^{-\lambda}]^M$, differentiating twice gives $g_M''(\lambda) = M(1+\lambda)^{M-2} e^{-M\lambda}(1 - M\lambda^2)$, locating the inflection point at $\lambda = 1/\sqrt{M}$ and the $M$-lineage median threshold at $(1 + \lambda_{50\%})e^{-\lambda_{50\%}} = 2^{-1/M}$. Numerical Newton iteration for $M = 2$ gives $\lambda_{50\%}(2) = 1.0779604\ldots$ and continuous $N_{50\%}(2, 3 \times 10^{-5}) = 35{,}932.015$ (minimum integer 35,933). For the stricter $C_m \geq 5$ threshold, $\sum_{k=0}^{4} \lambda^k e^{-\lambda}/k! = 2^{-1/2}$ gives $\lambda_{50\%} = 3.59650$, continuous $N_{50\%} = 119{,}883.48$, and minimum integer 119,884. $\square$

**Proposition 3** (Exact dilution inequality and overlapping-support generalization for global concentration)**.** *Let a baseline repertoire have clonotype frequencies $f_0 = \{f_i^{(0)}\}$ ($\sum_i f_i^{(0)} = 1$) with Simpson concentration $H_0 = p_{C2}^{(0)} = \sum_i (f_i^{(0)})^2$. Suppose an acute response adds clonal mass $\Delta > 0$ (relative to baseline mass) distributed across normalized weights $w = \{w_i\}$ ($\sum_i w_i = 1$, $H_{\mathcal{W}} = \sum_i w_i^2$) with inner-product overlap $\langle f_0, w \rangle = \sum_i f_i^{(0)} w_i \geq 0$. Then post-influx Simpson concentration is*

$$H_1 = p_{C2}^{(1)} = \frac{H_0 + 2\Delta \langle f_0, w \rangle + \Delta^2 H_{\mathcal{W}}}{(1 + \Delta)^2},$$

*and consequently $H_1 < H_0$ if and only if*

$$2\langle f_0, w \rangle + \Delta H_{\mathcal{W}} < (2 + \Delta)\, H_0.$$

*In the disjoint-support special case ($\langle f_0, w \rangle = 0$), this reduces to $p_{C2}^{(1)} = (p_{C2}^{(0)} + \Delta^2 H_{\mathcal{W}})/(1 + \Delta)^2$ and $\Delta H_{\mathcal{W}} < (2 + \Delta)p_{C2}^{(0)}$ (Equation 5 in STAR Methods; Figure 4C). For finite integer counts on disjoint subsets of sizes $n_0$ and $n_{\mathcal{W}}$ ($n = n_0 + n_{\mathcal{W}}$), the unbiased finite-sample Simpson estimator satisfies $U_{\text{total}} = \frac{n_0(n_0-1)U_0 + n_{\mathcal{W}}(n_{\mathcal{W}}-1)U_{\mathcal{W}}}{n(n-1)}$.*

*Proof.* Post-influx normalized frequencies are $f_i^{(1)} = (f_i^{(0)} + \Delta w_i)/(1 + \Delta)$, summing to 1. Expanding $\sum_i (f_i^{(1)})^2$ directly gives $(H_0 + 2\Delta \langle f_0, w \rangle + \Delta^2 H_{\mathcal{W}})/(1 + \Delta)^2$. Subtracting $H_0$ gives $H_1 - H_0 = \frac{\Delta[2\langle f_0, w \rangle + \Delta H_{\mathcal{W}} - (2+\Delta)H_0]}{(1+\Delta)^2}$, which is strictly negative for $\Delta > 0$ if and only if $2\langle f_0, w \rangle + \Delta H_{\mathcal{W}} < (2 + \Delta)H_0$. Numerically across 1,983 valid draws out of 2,000 random overlapping attempts, the overlap identity held to maximum absolute error $3.33 \times 10^{-16}$. When an existing apex clone expands ($f_0 = (0.9, 0.1)$, $w = (1, 0)$, $\Delta = 0.1$), true $H_1 = 0.835 > H_0 = 0.820$ whereas the disjoint formula yields 0.686, illustrating why $\langle f_0, w \rangle$ is required whenever pre-existing clones re-expand. $\square$

### Supplementary Note 2: Technical Audit of Public-Repository Measurement Invariants

**1. International ImMunoGeneTics (IMGT) *TRBV* paralog canonicalization distinguishes germline indistinguishable V-sets from subfamily pooling.** Human *TRBV* subgroups on chromosome 7q34 contain paralogous gene pairs with near-identical $3'$ framework sequences. Omer et al.[3] characterized germline-indistinguishable short-read V-gene sets (*TRBV6-2/TRBV6-3*, *TRBV12-3/TRBV12-4*, *TRBV3-1/TRBV3-2*, and *TRBV6-5/TRBV6-6*). On Pogorelyy donor S2 (abundance top-50 recovery 25/50), matching labels on exact (nucleotide CDR3, V gene, J gene) keys recovered 27/50 (+4.0 percentage points [pp]), and collapsing strictly on Omer et al. indistinguishable V-sets rescued two split responders (*TRBV3-1/TRBV3-2* and *TRBV12-3/TRBV12-4*) to 29/50 (+8.0 pp). Collapsing across whole IMGT *TRBV* subfamilies rescued two additional identical-CDR3 nucleotide rows assigned to *TRBV6-1/TRBV6-5*, raising recovery to 31/50 (+12.0 pp; Figure 5A and Supplementary Table 9). Even within a single repertoire, grouping by (amino-acid CDR3, V subfamily) without first collapsing counts across paralogous V-gene calls on identical CDR3 nucleotide sequences caused 3,214 clonotype groups across the nine DeWitt day-14 peripheral blood mononuclear cell (PBMC) samples—including 2,865 groups possessing only a single distinct nucleotide sequence—to exhibit spurious paralog-duplicate “synonymous” multiplicity. Clone-unit sensitivity across all three definitions (V-subfamily pooling, Omer et al. V-sets, and exact nucleotide/V/J keys) is reported in Supplementary Table 11.

**2. Post-canonicalization singleton-truncation invariance and explicit productivity filtering.** Across federated Adaptive Immune Receptor Repertoire (AIRR) Data Commons nodes, deposits differ in both singleton retention and non-productive rearrangement handling[4,5]. In dewitt-2015-jvi on VDJServer, 3 of 9 day-0 PBMC files and 5 of 9 day-14 PBMC files contain zero single-count ($c_i = 1$) rows, whereas the remaining retained-singleton PBMC files hold 35.69%–74.01% of total templates in singletons on day 0 and 0.58%–1.70% on day 14. Raw template-sum denominators therefore shift apparent clone frequencies and Simpson concentration by up to threefold across samples within the same study. Similarly, auditing 200 sampled rows per deposit showed non-productive rearrangements comprising 19.5% of rows in Rawat, 31.5% in Mitchell, 35.0% in Karakus, and 23.0% in DeWitt, with several non-productive rows still carrying populated amino-acid junction strings. Filtering explicitly on productive rearrangements and normalizing over the top $K_{\text{core}} = 1{,}000$ non-singleton ($c_i \geq 2$) canonical clonotypes guarantees exact invariance to post-canonicalization singleton stripping (returning an undefined value rather than a numeric sentinel if $M_{c \geq 2} = 0$).

**3. Autologous nucleotide Jaccard fingerprinting across nominal longitudinal pairs.** In multi-center repositories such as ImmuneCODE[6], distinct clinical sub-sites occasionally assign overlapping numeric subject identifiers. Computing top-500 nucleotide Jaccard overlap across all 76 candidate multi-timepoint COVID-19 pairs separated true autologous draws (Jaccard 0.167–0.758) cleanly from 12 cross-patient collisions (Jaccard $= 0.00000$; 11/24 in ImmuneCODE NIH/NIAID, such as BS-GN-0011-T0 vs. BS-EQ-0006-T1 under subject identifier 0000079, and 1/19 in ImmuneCODE DLS, KH20-09742 vs. KH20-11686 under subject identifier 550041300; Figure 5B and Supplementary Table 10B).

**4. Supplementary Code Provenance.** The accompanying code deposit (`https://github.com/AsiaeeLab/decrowd-tcr`) provides the installable Python package (`decrowdtcr`, with command-line interface) and its mirroring installable R package (`r-package/decrowdtcr`), together with reproducible analysis scripts (`scripts/02_analyze.py`, `scripts/03_make_figures_tables.py`, and `walkthrough-r/refit_real_folds.R`), bundled numeric feature inputs and fold-specific training manifests, invariant unit tests, nested ablation and CMV construct scripts, frozen model checkpoints, figure generators, and the refactored native-R Markdown walkthrough suite (`walkthrough-r/*.Rmd`) calling `library(decrowdtcr)`. Default reproduction runs from the bundled numeric features and fold-specific inputs without reassembling raw sequencing reads or regenerating missing upstream OLGA strata.

### Supplementary Figure S1

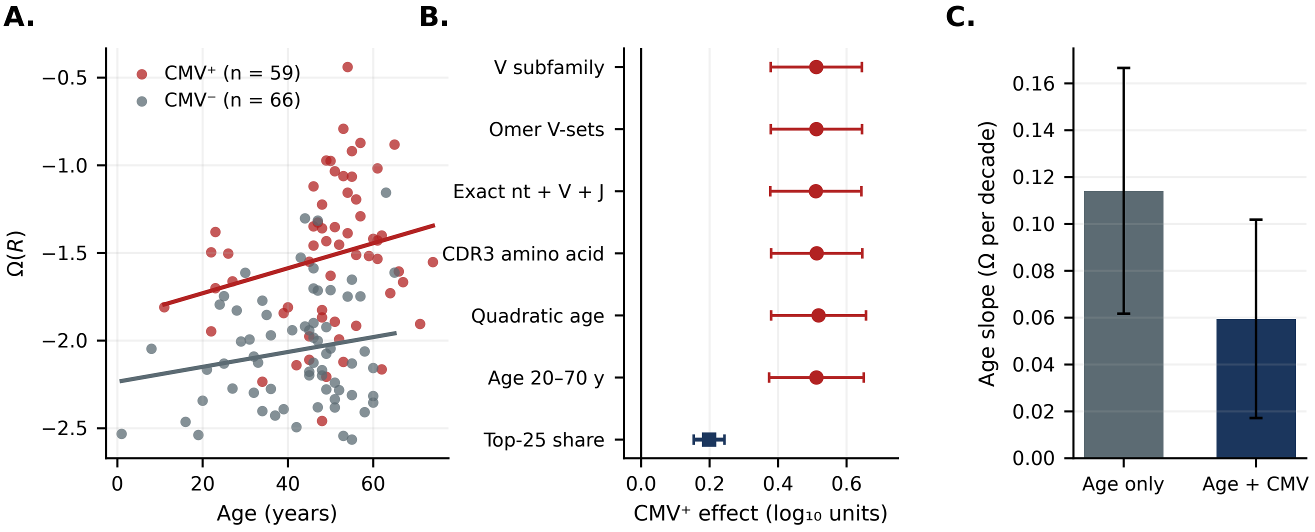


**Figure S 1. Direct construct validation of dominant-clone concentration $\Omega(R)$ against experimentally measured cytomegalovirus (CMV) serostatus across 125 healthy donors in Emerson et al. (2017).** **A.** Distribution of $\Omega(R)$ across chronological age (1.0–74.0 years, including four participants under 18) stratified by CMV serostatus ($n = 59$ CMV-positive vs. $n = 66$ CMV-negative Emerson healthy donors; median $\Omega = -1.50$ vs. $-2.11$, Mann–Whitney $P = 3.73 \times 10^{-11}$). **B.** Multivariable ordinary least squares (OLS) estimates (HC3 heteroskedasticity-consistent 95% confidence intervals) of the CMV seropositivity shift in $\Omega(R)$ adjusted for age, sex, and $\log_{10}$(templates) across all four clonotype definitions (V-subfamily $+0.512$, Omer V-sets $+0.512$, exact nucleotide+V+J $+0.510$, amino-acid-only $+0.513$, quadratic age, and age 20–70 y; all $P < 6 \times 10^{-14}$; 3.25-fold in $10^{\Omega}$). The separately defined top-25 core share ($\log_{10} \mathrm{Apex}_{25}$, navy square) shifts by $+0.199$ (1.58-fold, $P = 4.62 \times 10^{-18}$). **C.** Cross-sectional attenuation of the Emerson age slope (plotted per decade: $+0.114$ vs. $+0.060$ $\log_{10}$ units per decade; equivalently $+0.0114$ vs. $+0.0060$ $\log_{10}$ $\mathrm{yr}^{-1}$, $P = 0.0059$) after adjusting for CMV serostatus; in the same multivariable regression, sequencing depth ($\log_{10}$ templates) showed no measurable effect.

### Supplementary Tables 1–12

**Supplementary Table 1: Lifespan dominant-clone concentration $\Omega(R)$ and top-25 core clonal share across right-closed chronological age brackets.** Summary across $n = 560$ healthy blood repertoires from 485 unique donors spanning four cohorts (Rawat $n = 188$, Karakus $n = 147$, Mitchell $n = 100$ from 25 control donors, Emerson $n = 125$). Overall two-sided Spearman $r = 0.404$ ($P = 2.38 \times 10^{-23}$), unique-donor $r = 0.358$ ($P = 4.13 \times 10^{-16}$), donor-clustered cohort-fixed-effects age slope $+0.0107 \log_{10} \text{yr}^{-1}$ (standard error [SE] 0.0019, $P = 2.31 \times 10^{-8}$), and Emerson-only $r = 0.299$ ($P = 7.07 \times 10^{-4}$). In the Karakus longitudinal healthy adolescent arm (16 donors aged 13.1–18.9 years at first draw; 61 serial draws spanning 0.39–3.98 years, median interval 1.75 years), first-to-last donor ordering persisted with Spearman $r = 0.847$ ($P = 3.47 \times 10^{-5}$; median $|\Delta\Omega| = 0.157 \log_{10}$ units), and remained $r = 0.857$ ($P = 1.81 \times 10^{-4}$) after excluding three probable donor aliases overlapping the cross-sectional index/atlas ($n = 13$).

| Age bracket | Healthy repertoires ($n$) | Median $\Omega(R)$ | Mean $\Omega(R)$ | Median top-25 share (%) |
|---|---:|---:|---:|---:|
| $\leq 10$ y | 160 | $-2.334$ | $-2.232$ | 22.16 |
| $(10, 20]$ y | 116 | $-2.085$ | $-2.035$ | 28.34 |
| $(20, 30]$ y | 92 | $-1.954$ | $-1.885$ | 36.18 |
| $(30, 45]$ y | 93 | $-1.941$ | $-1.842$ | 37.66 |
| $(45, 60]$ y | 84 | $-1.722$ | $-1.715$ | 42.15 |
| $(60, 74]$ y | 15 | $-1.606$ | $-1.596$ | 52.77 |

**Supplementary Table 2: Numerical Monte Carlo verification of Propositions 1 and 2.** Panel A compares analytical interior peak $x^*(\alpha) = \mu_1 + \alpha\sigma_1^2$ and expected stationary apex $\mathbb{E}[X_{(1)}] = x_{\min} + H_{n_{\text{bg}}}/\alpha$ ($\mu_1 = -6.8$, $\sigma_1 = 0.85$, $f_{\min} = 10^{-5}$, $n_{\text{bg}} = 50{,}000$) against 400 Monte Carlo replicates. Panel B compares exact Proposition 2 conditional Poisson collision probabilities $P_{\text{wave}}(N)$ ($M = 2$, $f_{\text{sec}} = 3 \times 10^{-5}$; continuous $N_{50\%} = 35{,}932.015$, minimum integer $\lceil N_{50\%} \rceil = 35{,}933$; displayed grid spans 1.92 $\log_{10}$ units vs. 2.40 decades in Figure 4A) against 50,000 Poisson trials.

| **A. Proposition 1: Pareto background vs. log-normal acute burst** | | | | | |
|---:|---:|---:|---:|---:|:---|
| Pareto $\alpha$ | $x^*(\alpha)$ ($\ln f$) | $f^*(\alpha)$ | Analyt. $\mathbb{E}[X_{(1)}]$ | MC $\bar{X}_{(1)}$ | Order-stat. comparison |
| 2.60 | $-4.9215$ | $7.29 \times 10^{-3}$ | $-7.1295$ | $-7.1549$ | $\mathbb{E}[X_{(1)}] \leq x^* + 0.3$ |
| 2.00 | $-5.3550$ | $4.72 \times 10^{-3}$ | $-5.8144$ | $-5.8253$ | $\mathbb{E}[X_{(1)}] \leq x^* + 0.3$ |
| 1.50 | $-5.7163$ | $3.29 \times 10^{-3}$ | $-3.9149$ | $-3.9600$ | $\mathbb{E}[X_{(1)}] > x^* + 0.3$ |
| 1.15 | $-5.9691$ | $2.56 \times 10^{-3}$ | $-1.6025$ | $-1.5484$ | $\mathbb{E}[X_{(1)}] > x^* + 0.3$ |
| **B. Proposition 2: Quadratic sampling-depth collision horizon ($M = 2$, $f_{\text{sec}} = 3 \times 10^{-5}$)** | | | | | |
| Depth $N$ | $\lambda = N f_{\text{sec}}$ | Exact $P_{\text{wave}}(N)$ | MC $\hat{P}_{\text{wave}}(N)$ | $\lvert P - \hat{P} \rvert$ | Depth regime |
| 3,000 | 0.0900 | 0.00762 | 0.00800 | 0.00038 | Shallow scTCR ($< 1\%$) |
| 10,000 | 0.3000 | 0.07251 | 0.07250 | 0.00001 | Onset regime (7.3%) |
| 35,932 | 1.0780 | 0.50000 | 0.49982 | 0.00018 | Nearest to $N_{50\%}$ ($\lceil N_{50\%} \rceil = 35{,}933$) |
| 100,000 | 3.0000 | 0.96034 | 0.96084 | 0.00050 | Deep bulk (96.0%) |
| 250,000 | 7.5000 | 0.99998 | 0.99998 | 0.00000 | Saturated UMI bulk |

**Supplementary Table 3: Empirical verified-positive yield (%) across snapshot abundance rank bins.** Values denote mean verified-positive percentage across donors in each cohort and ground-truth track (parentheses in ranks 1–10 report reference-abundant non-qualifying percentage on longitudinal tracks—where the 7 ImmuneCODE contracting pairs use a later convalescent draw as the reference—and day-14 fluorescence-activated cell sorting (FACS) depletion [$c_a = 0$ or $f_a < 0.5\, f_{\mathrm{PBMC},14}$] on same-day Track B). On denominator-free DeWitt day-14 activated-sort presence ($\geq 3$ sorted molecules), positivity declines monotonically from 93.33% (ranks 1–10) to 28.69% (ranks 501–1,000), showing that Track B's interior peak depends on the $5\times$ enrichment denominator.

| Cohort and ground-truth track | 1–10 (Byst./Depl.) | 11–25 | 26–50 | 51–100 | 101–250 | 251–500 | 501–1,000 |
| --- | --- | --- | --- | --- | --- | --- | --- |
| Pogorelyy YF 20–23 y ($n = 6$, long.) | 20.00 (80.00) | 31.11 | 34.00 | 37.00 | 38.78 | 31.53 | 28.93 |
| DeWitt YF ($n = 9$, Track A long.+FACS) | 3.33 (96.67) | 6.67 | 8.00 | 10.67 | 10.00 | 10.84 | 10.18 |
| DeWitt YF ($n = 9$, Track B same-day FACS) | 5.56 (35.56) | 11.11 | 13.33 | 14.89 | 14.44 | 13.96 | 12.24 |
| Minervina COVID RNA ($n = 2$, long.) | 0.00 (100.00) | 0.00 | 10.00 | 13.00 | 8.33 | 11.00 | 11.50 |
| ImmuneCODE expand. gDNA ($n = 55$) | 5.82 (83.64) | 8.36 | 9.24 | 9.96 | 8.23 | 4.71 | 0.99 |
| ImmuneCODE contract. gDNA ($n = 7$) | 11.43 (62.86) | 12.38 | 16.00 | 20.57 | 17.43 | 12.86 | 6.17 |

**Supplementary Table 4: Bidirectional cross-assay and out-of-sample labeled-hit yield (%) across clone budgets.** Pogorelyy and Minervina cohorts are donor-disjoint (maximum top-1,000 nucleotide Jaccard overlap $5.0 \times 10^{-4}$). All yellow-fever cross-validation (CV) folds use fully nested baseline calibration and enforced biophysical sign constraints.

| Benchmark track | Method | Yield@25 | Yield@50 | Yield@100 | Yield@200 |
|---|---|---|---|---|---|
| Pogorelyy YF RNA ($n = 6$) | `Abundance_Rank` | 26.67 | 30.33 | — | — |
| | `A_refstd` | 28.00 | 35.00 | — | — |
| | `C_const` ($\bar{\alpha}$) | 60.67 | 53.00 | — | — |
| | `Transfer_FromDeWitt` (gDNA→RNA) | 54.00 | 47.67 | — | — |
| | `DecrowdTCR` (LOFO) | 58.00 | 48.00 | — | — |
| DeWitt YF Track A ($n = 9$) | `Abundance_Rank` | 5.33 | 6.67 | — | — |
| | `A_refstd` | 6.22 | 7.56 | — | — |
| | `C_const` ($\bar{\alpha}$) | 25.33 | 21.78 | — | — |
| | `Transfer_FromPogorelyy` (RNA→gDNA) | 12.00 | 11.56 | — | — |
| | `DecrowdTCR` (LODO) | 21.33 | 17.11 | — | — |
| DeWitt YF Track B ($n = 9$) | `Abundance_Rank` | 8.89 | 11.11 | — | — |
| | `C_const` ($\bar{\alpha}$) | 28.89 | 26.00 | — | — |
| | `Transfer_FromPogorelyy` (RNA→gDNA) | 18.67 | 18.44 | — | — |
| | `DecrowdTCR` (LODO) | 25.78 | 22.67 | — | — |
| Minervina COVID-19 RNA ($n = 2$) | `Abundance_Rank` | 0.00 | 5.00 | — | — |
| | `C_const` ($\bar{\alpha}$) | 36.00 | 25.00 | — | — |
| | `DecrowdTCR` (frozen YF15) | 36.00 | 24.00 | — | — |

**Supplementary Table 5: Head-to-head comparison against exact OLGA 1.3.0-calibrated ALICE (bundled full-repertoire vs. shared top-1,500 shortlist) and baseline-free 2-year NS4b-dextramer memory and day-15 FACS validation on donor S1 (archived replicate-1 denominator).** Across the six scored Pogorelyy day-15 snapshots, 4,083 of 6,520 verified-positive clonotypes (62.6%) lacked an observed interior single-mismatch neighbor. Bundled ALICE ranks the full mapped repertoire ($1,810/4,428$ OLGA-supported donor/V/J strata); shared-shortlist ALICE ranks the identical top-1,500 $z_{\text{core}}$ candidates with identical tie-breaking. Independent replicate-2 denominator-decoupled and denominator-free S1 checks appear in Supplementary Table 11.

| Evaluation dataset | Method | Yield@25 | Yield@50 | Yield@100 | Yield@200 |
|---|---|---|---|---|---|
| Pogorelyy longitudinal ($n = 6$) | `Abundance_Rank` | 26.67 | 30.33 | — | — |
| | `ALICE_Basic` (bundled) | 11.33 | 9.67 | 7.67 | 7.50 |
| | `ALICE_Abundance` (bundled) | 16.00 | 15.33 | 16.00 | 12.17 |
| | `ALICE_Basic` (shared 1,500) | 63.33 | 56.33 | 45.50 | 38.08 |
| | `ALICE_Abundance` (shared 1,500) | 64.67 | 59.67 | 53.83 | 42.75 |
| | `B_donor` (Prop. 1 donor tail only) | 29.33 | 32.00 | — | — |
| | `C_const` ($\bar{\alpha}$) | 60.67 | 53.00 | — | — |
| | `DecrowdTCR` (LOFO) | 58.00 | 48.00 | — | — |
| S1 2-yr NS4b dextramer+ | `Abundance_Rank` | 8.00 | 16.00 | — | — |
| (`SRR7958119`, 105 pos., no d0) | `ALICE_Basic` (`OLGA 1.3.0`) | 0.00 | 0.00 | 0.00 | 0.00 |
| | `ALICE_Abundance` (`OLGA 1.3.0`) | 0.00 | 0.00 | 2.00 | 2.50 |
| | `Transfer_FromDeWitt` | 8.00 | 4.00 | — | — |
| | `DecrowdTCR` (LOFO) | 20.00 | 20.00 | — | — |
| S1 d15 $DR^{+}CD38^{+}$ FACS | `Abundance_Rank` | 24.00 | 24.00 | — | — |
| (`SRR7958117`, 2,018 pos., no d0) | `ALICE_Basic` (`OLGA 1.3.0`) | 24.00 | 20.00 | 26.00 | 20.50 |
| | `ALICE_Abundance` (`OLGA 1.3.0`) | 28.00 | 24.00 | 24.00 | 23.50 |
| | `Transfer_FromDeWitt` | 56.00 | 52.00 | — | — |
| | `DecrowdTCR` (LOFO) | 40.00 | 42.00 | — | — |

**Supplementary Table 6: Seven-cohort autologous longitudinal benchmark ($N = 79$ donors: 15 yellow-fever development + 64 external SARS-CoV-2), $\Omega(R)$ tertiles, and resting-blood reference-tail checks.** All five SARS-CoV-2 cohorts ($N = 64$ donors) were scored with frozen yellow-fever Proposition 1 Bayesian parameters (DecrowdTCR; Equation 2 in STAR Methods). Pooled 79-donor (76 clusters) exact integer top-50 totals (3,950 slots): abundance 403 (10.20%), DecrowdTCR 586 (14.84%, two-sided cluster-sum Wilcoxon $P = 1.36 \times 10^{-4}$). Panel B reports absolute gain (pp), unsmoothed pooled ratio (total D hits / total A hits), and +1-hit (+4 pp) smoothed per-donor ratio (plus +1-pp ratios 2.94×, 6.43×, 5.80×, driven by 9, 15, and 14 zero-abundance donors). Full nested ablations and clone-unit sensitivity checks appear in Supplementary Table 11.

| **A. Cohort-level top-25 labeled-hit yield (%) across $N = 79$ autologous donors** | | | | | |
|---|---|---|---|---|---|
| Cohort / $\Omega(R)$ stratum | $n$ | `Abund.` | `Ref. std.` | `Const.` $\bar{\alpha}$ | `DecrowdTCR` |
| Pogorelyy YF (UMI-RNA, LOFO) | 6 | 26.67 | 28.00 | 60.67 | 58.00 |
| DeWitt YF (gDNA, LODO) | 9 | 5.33 | 6.22 | 25.33 | 21.33 |
| Minervina COVID-19 (UMI-RNA) | 2 | 0.00 | 0.00 | 36.00 | 36.00 |
| ImmuneCODE ISB COVID-19 (gDNA) | 27 | 4.89 | 5.93 | 9.04 | 10.81 |
| ImmuneCODE NIH COVID-19 (gDNA) | 12 | 3.00 | 3.33 | 8.00 | 7.00 |
| ImmuneCODE DLS COVID-19 (gDNA) | 18 | 16.22 | 17.11 | 14.89 | 18.00 |
| ImmuneCODE HUniv COVID-19 (gDNA) | 5 | 5.60 | 5.60 | 10.40 | 10.40 |
| **All 7 cohorts combined** | **79** | **8.81** | **9.62** | **16.76** | **17.27** |
| **External SARS-CoV-2 only** | **64** | **7.62** | **8.38** | **11.44** | **12.88** |
| **B. Dominant-clone concentration $\Omega(R)$ tertiles across $N = 79$ donors** | | | | | |
| `T1`: Low ceiling (+9.93 pp; pooled 1.70×; +1-hit 1.78×) | 27 | 14.22 | — | 22.67 | 24.15 |
| `T2`: Mid ceiling (+8.15 pp; pooled 2.23×; +1-hit 2.59×) | 26 | 6.62 | — | 14.15 | 14.77 |
| `T3`: High ceiling (+7.23 pp; pooled 2.34×; +1-hit 2.37×) | 26 | 5.38 | — | 13.23 | 12.62 |
| **C. Paired cluster-sum Wilcoxon contrasts (exact integer hits, two-sided / one-sided $P$)** | | | | | |
| Paired contrast | Clusters | Base | Model | $\Delta$ hits | Two-sided (one-sided) $P$ |
| `DecrowdTCR` vs. `Abund.` (all Y@25) | 76 | 174 | 341 | +167 | $2.84 \times 10^{-5}$ ($1.42 \times 10^{-5}$) |
| `DecrowdTCR` vs. `Abund.` (all Y@50) | 76 | 403 | 586 | +183 | $1.36 \times 10^{-4}$ ($6.78 \times 10^{-5}$) |
| YF15 (`DecrowdTCR` vs. `Abund.` Y@25) | 12 | 52 | 135 | +83 | $2.93 \times 10^{-3}$ ($1.46 \times 10^{-3}$) |
| COVID (`DecrowdTCR` vs. `Abund.` Y@25) | 64 | 122 | 206 | +84 | $1.42 \times 10^{-3}$ ($7.09 \times 10^{-4}$) |
| COVID (`DecrowdTCR` vs. `Const.` $\bar{\alpha}$ Y@25) | 64 | 183 | 206 | +23 | 0.151 (0.0753) |
| COVID (`DecrowdTCR` vs. `Const.` $\bar{\alpha}$ Y@50) | 64 | 318 | 365 | +47 | 0.0826 (0.0413) |
| **D. Resting-blood empirical reference-tail checks ($P_{\text{conf}} \leq 0.10$)** | | | | | |
| Assay comparison (med. $P_{\text{conf}}$) | Pairs | Rest. | Acute | Rest. flag | Acute flag |
| DeWitt gDNA (d0 vs. d14; med. 0.515) | 9 | 2.33 | 5.93 | 0/9 | 1/9 |
| UMI-RNA (d−7/2018 vs. d15; med. 0.529) | 8 | 6.88 | 6.37 | 1/8 | 0/8 |

**Supplementary Table 7: Descriptive transfer evaluation across six Eberhardt human papillomavirus-positive ($HPV^+$) head and neck squamous cell carcinoma (HNSCC) $PD\text{-}1^+CD8^+$ tumor-infiltrating lymphocyte (TIL) single-cell TCR sequencing (scTCR-seq) biopsies (3 patients) retaining the first sequence-valid *TRB* per unique cell barcode.** Raw Eberhardt files lack a productivity annotation column; excluding barcodes with multiple distinct valid *TRB* sequences (106 in the HPV34 metastatic lymph node and 103 in the HPV34 primary tumor) gave identical abundance and DecrowdTCR top-25 yields across all six biopsies. Frozen yellow-fever DecrowdTCR parameters achieved +8.0 pp lift in the HPV34 primary tumor (6/25 vs. 4/25), +4.0 pp in the HPV51 primary tumor (1/25 vs. 0/25), and tied at 12.00% (3/25) in the deepest biopsy (HPV34 metastatic lymph node, $N = 7{,}576$ cells; Figure 4B).

| Biopsy sample | Cells $N$ | Core clones | HPV-tet+ | Wave+ | `Abund.` Y@25 | `DecrowdTCR` Y@25 |
|---|---|---|---|---|---|---|
| `HPV34_met_lymph_node` | 7,576 | 520 | 24 | 12.5% | 12.00% | 12.00% |
| `HPV34_primary_tumor` | 5,678 | 393 | 17 | 23.5% | 16.00% | 24.00% |
| `HPV51_met_lymph_node` | 4,142 | 343 | 0 | — | 0.00% | 0.00% |
| `HPV7_primary_tumor` | 2,914 | 264 | 2 | 0.0% | 0.00% | 0.00% |
| `HPV51_primary_tumor` | 2,783 | 214 | 2 | 0.0% | 0.00% | 4.00% |
| `HPV7_met_lymph_node` | 2,210 | 228 | 2 | 0.0% | 0.00% | 0.00% |

**Supplementary Table 8: Same-snapshot partition bookkeeping of Proposition 3 (Equation 5 in STAR Methods; Figure 4C) across 17 acute viral snapshots.** Contemporaneous decomposition compares background Simpson concentration $p_{C2}^{(0)}$ against total snapshot $p_{C2}^{(1)}$ (exact arithmetic partition identity error $< 1.18 \times 10^{-17}$, maximum $1.1709 \times 10^{-17}$, across all 17 snapshots); $\Delta\Omega = \Omega_{\text{acute}} - \Omega_0$ compares acute vs. day-0 repertoires where paired day-0 blood was collected on the identical assay (Figure 4D). Independent technical-replicate $\Delta\Omega$ checks appear in Supplementary Table 12.

| Cohort | Donor | $\log_{10} p_{C2}^{(0)}$ | $\log_{10} p_{C2}^{(1)}$ | $\Delta$ | $H_{\mathcal{W}}$ | $\frac{\Delta H_{\mathcal{W}}}{(2+\Delta)p_{C2}^{(0)}} < 1$ | Diluted | $\Delta\Omega$ |
|---|---|---:|---:|---:|---:|:---:|:---:|---:|
| Pogorelyy YF | P1 | −4.3615 | −4.3286 | 0.0504 | 0.00326 | False (1.841) | False | −0.1755 |
| Pogorelyy YF | P2 | −4.3897 | −4.3468 | 0.0463 | 0.00396 | False (2.200) | False | −0.2173 |
| Pogorelyy YF | Q1 | −2.9775 | −2.9950 | 0.0250 | 0.01538 | True (0.181) | True | −0.6523 |
| Pogorelyy YF | Q2 | −2.8529 | −2.8395 | 0.0713 | 0.05070 | False (1.243) | False | −0.1331 |
| Pogorelyy YF | S1 | −4.3051 | −4.2043 | 0.0488 | 0.00807 | False (3.877) | False | −0.2630 |
| Pogorelyy YF | S2 | −4.2837 | −4.2249 | 0.0599 | 0.00415 | False (2.321) | False | −0.1993 |
| DeWitt YF | Subject01 | −2.6149 | −2.6276 | 0.0150 | 0.00662 | True (0.020) | True | −0.1822 |
| DeWitt YF | Subject02 | −4.2076 | −4.2143 | 0.0108 | 0.00330 | True (0.285) | True | +0.0478 |
| DeWitt YF | Subject03 | −5.1457 | −5.1152 | 0.0289 | 0.00116 | False (2.316) | False | −0.0684 |
| DeWitt YF | Subject04 | −3.3764 | −3.3865 | 0.0127 | 0.00534 | True (0.080) | True | +0.0340 |
| DeWitt YF | Subject05 | −3.1718 | −3.1795 | 0.0091 | 0.00428 | True (0.029) | True | +0.0996 |
| DeWitt YF | Subject06 | −4.0350 | −4.0232 | 0.0117 | 0.03483 | False (2.196) | False | +0.0909 |
| DeWitt YF | Subject07 | −2.4116 | −2.4626 | 0.0645 | 0.00699 | True (0.056) | True | −0.2170 |
| DeWitt YF | Subject08 | −2.6981 | −2.7088 | 0.0128 | 0.01091 | True (0.035) | True | −0.1113 |
| DeWitt YF | Subject09 | −2.9189 | −2.9324 | 0.0168 | 0.00969 | True (0.067) | True | −0.1009 |
| Minervina COVID | COVID_M | −2.1849 | −2.2153 | 0.0367 | 0.00965 | True (0.027) | True | — |
| Minervina COVID | COVID_W | −2.4744 | −2.4857 | 0.0132 | 0.00733 | True (0.014) | True | — |

**Supplementary Table 9: Exact nucleotide sequences and *TRBV* paralog assignments of the four responder clonotypes on Pogorelyy donor S2 (Figure 5A).** Ranks 43 and 44 (*TRBV3-1*/*TRBV3-2* and *TRBV12-3*/*TRBV12-4*) belong to Omer et al. (2022) indistinguishable germline V-gene sets (27 → 29 of 50, +4 → +8 pp over abundance 25/50); ranks 19 and 36 (*TRBV6-1*/*TRBV6-5*) are rescued under whole V-subfamily canonicalization (29 → 31 of 50, +12 pp).

| Rank | Exact CDR3 nucleotide sequence | Scored V | Label V | J call | Paralog tier |
| ---: | :--- | :---: | :---: | :---: | :--- |
| 19 | TGTGCCAGCAGTCAAACTAGCGGGGGGGCCTACGAGCAGTACTTC | TRBV6-1 | TRBV6-5 | TRBJ2-7 | Subfamily only |
| 36 | TGTGCCAGCAGTCCGGGGACAGCATACGAGCAGTACTTC | TRBV6-1 | TRBV6-5 | TRBJ2-7 | Subfamily only |
| 43 | TGTGCCAGCAGTAATTTAGCGGGAGGGCCCTACGAGCAGTACTTC | TRBV3-1 | TRBV3-2 | TRBJ2-7 | Omer 2022 V-set |
| 44 | TGTGCCAGCAGTTTATTCGGGGGGCCGGAGACCCAGTACTTC | TRBV12-3 | TRBV12-4 | TRBJ2-5 | Omer 2022 V-set |

**Supplementary Table 10: Age-specification sensitivity of donor-level logged finite-sample Simpson concentration ($\Delta \log_{10} p_{C2}$) in type 1 diabetes blood cohorts (one row per unique subject; Figure 5C) and representative failed identity checks in ImmuneCODE (Figure 5B).** Panel A reports OLS estimates on $\log_{10} p_{C2}$ with HC3 standard errors adjusted for $\log_{10}(\text{templates})$, non-productive row fraction, and sex (Rawat 488/488, Karakus 447/447, Mitchell 196/197 unique subjects fitted after excluding one five-template case with zero Simpson concentration). Among unrelated healthy controls alone, $\log_{10} p_{C2}$ increases $+0.0200\,\text{yr}^{-1}$ (1.58-fold per decade, Wald $P = 3.9 \times 10^{-4}$) in Rawat and $+0.0495\,\text{yr}^{-1}$ (3.13-fold per decade, Wald $P = 1.0 \times 10^{-3}$) in Karakus.

| **A. Donor-level T1D case-control contrasts on** $\log_{10} p_{C2}$ | | | | | |
| :--- | :--- | ---: | ---: | ---: | ---: |
| Cohort ($n$ full; restr.) | Med. age | Unadj. ($P$) | + Lin. ($P$) | + Quad. ($P$) | Overlap ($P$) |
| Rawat c1 (300/188; 155/159) | 16.9/28.6 y | $-0.461$ ($3.1 \times 10^{-9}$) | $-0.187$ (0.033) | $-0.072$ (0.41) | $-0.031$ (0.77) |
| Karakus (300/147; 258/113) | 11.9/10.4 y | $-0.290$ ($7.5 \times 10^{-4}$) | $-0.343$ ($4.5 \times 10^{-5}$) | $-0.341$ ($7.5 \times 10^{-5}$) | $-0.279$ ($2.2 \times 10^{-3}$) |
| Mitchell (171/25; 19/14) | 10.8/1.3 y | $+0.728$ ($1.7 \times 10^{-6}$) | $+0.367$ (0.031) | $+0.257$ (0.15) | $+0.383$ (0.16) |
| **B. Representative cross-patient `subject_id` collisions rejected in ImmuneCODE (12/76 pairs total)** | | | | | |
| Deposit | `subject_id` | Reference ID | Target ID | Top-500 Jacc. | Verdict |
| `immunecode_nih` | 0000079 | BS-GN-0011-T0 | BS-EQ-0006-T1 | 0.00000 | Cross-human |
| `immunecode_nih` | 0000098 | BS-GN-0007-T0 | BS-EQ-0009-T2 | 0.00000 | Cross-human |
| `immunecode_nih` | 0000069 | BS-GN-0005-T0 | BS-EQ-1-T2 | 0.00000 | Cross-human |
| `immunecode_dls` | 550041300 | KH20-09742 | KH20-11686 | 0.00000 | Cross-human |

**Supplementary Table 11: Nested Proposition 1 ablation ($A \rightarrow A^{+} \rightarrow A_{const}/B_{donor} \rightarrow C_{const} \rightarrow D_{prop1}$; Equation 2 in STAR Methods and Figure 3B,C), clone-unit sensitivity, ALICE native-threshold parity, and denominator-decoupled / denominator-free specificity checks.** Panel A shows exact integer hits across the 64 external SARS-CoV-2 patients (1,600 top-25 / 3,200 top-50 slots; identical hit totals on all 66 Jaccard-passing external pairs) and 15 yellow-fever development donors (375 / 750 slots, fully nested CV). Panel B isolates contrasts across all three clonotype definitions (two-sided paired Wilcoxon $P$; one-sided in parentheses). Panel C reports exact matched-budget recovery at ALICE's native Benjamini–Hochberg $q < 0.001$ threshold ($D > 2$), noting both mapped nucleotide calls and upstream significant amino-acid/V/J keys. Panel D reports S1 recovery under the independent day-15 replicate-2 PBMC denominator, raw denominator-free sorted presence, DeWitt FACS presence, and clean SARS-CoV-2 database overlap (Adaptive MIRA alone, 821 seq.; clean MIRA+dextramer union, 5,286 seq., excluding Table S3).

**A. Nested Proposition 1 ablation (subfamily primary clone unit; exact integer hits)**

| Model | Specification | ext64 @25 | ext64 @50 | yf15 @25 | yf15 @50 |
|---|---|---:|---:|---:|---:|
| A | Raw abundance (`A_abund`) | 122 | 282 | 52 | 121 |
| $A^{+}$ | Ref.-standardized $z_{core}$ (`A_refstd`) | 134 | 290 | 56 | 139 |
| $A_{const}$ | Prop. 1 const. $\bar{\alpha}$ abund. only (`A_const`) | 186 | 348 | 80 | 166 |
| $B_{donor}$ | Prop. 1 donor $\hat{\alpha}_R$ abund. only (`B_donor`) | 168 | 334 | 68 | 143 |
| $C_{const}$ | Marks + const. $\bar{\alpha} = 1.000$ (`C_const`) | 183 | 318 | 148 | 257 |
| $C_{shuf}$ | Marks + donor-shuffled $\hat{\alpha}_R$ (2,000 perm.) | 184.18 | 336.49 | — | — |
| $D_{prop1}$ | Full donor $\hat{\alpha}_R$ (`DecrowdTCR`) | 206 | 365 | 135 | 221 |
| $D_{loo}$ | Leave-clone-out $\hat{\alpha}_{R,-i}$ (`D_loo`) | 205 | 363 | 135 | 220 |

**B. Clone-unit sensitivity on 64 external SARS-CoV-2 patients (top-25 hits, two-sided / one-sided $P$)**

| Clone unit | Contrast | Base | Model D | $\Delta$ hits | $P$ two-sided (one-sided) |
|---|---|---:|---:|---:|---:|
| Subfamily | `D_prop1` vs. `A_abund` / `C_const` | 122 / 183 | 206 | +84 / +23 | 0.00142 / 0.151 (0.0753) |
| Subfamily | `D_prop1` vs. `B_donor` | 168 | 206 | +38 | 0.0372 (0.0186) |
| Subfamily | `D_loo` vs. `C_const` | 183 | 205 | +22 | 0.167 (0.0835) |
| Omer V-sets | `D_prop1` vs. `A_abund` / `C_const` | 122 / 178 | 199 | +77 / +21 | 0.00166 / 0.246 (0.123) |
| Omer V-sets | `D_loo` vs. `C_const` | 178 | 198 | +20 | 0.270 (0.135) |
| Exact NT+V+J | `D_prop1` vs. `A_abund` / `C_const` | 123 / 182 | 201 | +78 / +19 | 0.00187 / 0.291 (0.146) |
| Exact NT+V+J | `D_loo` vs. `C_const` | 182 | 202 | +20 | 0.285 (0.142) |

**C. ALICE native threshold parity ($q < 0.001$, $D > 2$, Pogorelyy $n = 6$ donors)**

| ALICE variant | Mapped calls (AA/V/J) | ALICE hits | `DecrowdTCR` matched | Donors won |
|---|---|---:|---:|---:|
| `ALICE_Basic` | 477 (1,030) | 39 (8.18%) | 195 (40.88%) | 6 / 6 |
| `ALICE_Abund.` | 2,494 (2,652) | 270 (10.83%) | 925 (37.09%) | 6 / 6 |

**D. Denominator-decoupled (S1 rep2), presence, and clean database checks (integer hits)**

| Endpoint | Budget | `Abund.` | `ALICE_Ab.` | `Zero-shot` | `DecrowdTCR` |
|---|---|---:|---:|---:|---:|
| S1 d15 FACS vs. rep2 | Top 25 / 50 | 6 / 12 | 7 / 12 | 14 / 26 | 10 / 20 |
| S1 d15 FACS pres. ($\geq 3$) | Top 25 / 50 | 25 / 50 | 11 / 16 | 20 / 37 | 20 / 40 |
| S1 2-yr NS4b vs. rep2 | Top 25 / 50 | 1 / 7 | 0 / 0 | 2 / 2 | 5 / 10 |
| S1 2-yr NS4b pres. ($\geq 1$) | Top 25 / 50 | 7 / 13 | 0 / 0 | 2 / 2 | 5 / 10 |
| S1 2-yr NS4b pres. ($\geq 3$) | Top 25 / 50 | 1 / 4 | 0 / 0 | 0 / 0 | 1 / 2 |
| S1 longitudinal rep2 | Top 25 / 50 | 10 / 21 | 7 / 10 | 19 / 35 | 19 / 34 |
| S1 VDJdb YF matches | Top 25 / 50 | 0 / 1 | 1 / 4 | 1 / 1 | 2 / 2 |
| DeWitt d14 FACS pres. ($\geq 3$) | Top 25 / 50 | 205 / 391 | — | 190 / 369 | 141 / 298 |
| ext64 MIRA only (821 seq) | Top 25 / 50 | 4 / 6 | — | — | 1 / 4 |
| ext64 MIRA+dext. (5,286 seq) | Top 25 / 50 | 17 / 32 | — | — | 22 / 39 |

**Supplementary Table 12: Emerson CMV construct regressions ($n = 125$ healthy donors; Figure 1C and Figure S1) and independent replicate longitudinal $\Delta\Omega$ checks ($n = 8$ RNA donors; Figure 4D).** Panel A reports multivariable OLS with HC3 standard errors for $\Omega(R)$ (and separately $\log_{10} \mathrm{Apex}_{25}$) on $\mathrm{CMV} + \mathrm{age} + \mathrm{sex} + \log_{10}(\mathrm{templates})$. Panel B compares coupled ($\Delta\Omega_{\text{coupled}} = \Omega_{\text{acute,rep1}} - \Omega_{0,\text{rep1}}$), independent-acute ($\Delta\Omega_{\text{indep-ac}} = \Omega_{\text{acute,rep2}} - \Omega_{0,\text{rep1}}$), and fully independent-pair ($\Delta\Omega_{\text{indep-both}} = \Omega_{\text{acute,rep2}} - \Omega_{0,\text{rep2}}$) longitudinal shifts across the six Pogorelyy donors with same-day day-0 technical replicates. All 6/6 Pogorelyy donors decline on every column (baseline $r = 0.943$, acute $r = 0.829$; noise-decoupled $\Omega_{0,\text{rep2}}$ vs. $\Delta\Omega_{\text{coupled}}$ $r = -0.257$, $P = 0.623$), alongside the two Minervina donors whose alternate baselines are from 2019 vs. 2018 (all-8 decoupled $r = +0.143$, $P = 0.736$).

| **A. Emerson CMV construct validity ($n = 125$: 59 CMV+, 66 CMV−; OLS with HC3 SE)** | | | | | |
|---|---|---|---|---|---|
| Clone unit / endpoint | $\hat{\beta}_{\text{CMV}}$ | HC3 SE | $P_{\text{CMV}}$ | $\hat{\beta}_{\text{age}}$ ($P$) | $R^2$ |
| V-subfamily $\Omega(R)$ (primary) | +0.5116 | 0.0679 | $4.99 \times 10^{-14}$ | +0.0060 (0.0059) | 0.391 |
| Omer 2022 V-sets $\Omega(R)$ | +0.5119 | 0.0680 | $5.01 \times 10^{-14}$ | +0.0061 (0.0052) | 0.392 |
| Exact NT+V+J $\Omega(R)$ | +0.5103 | 0.0679 | $5.56 \times 10^{-14}$ | +0.0061 (0.0048) | 0.390 |
| Amino-acid only $\Omega(R)$ | +0.5129 | 0.0679 | $4.39 \times 10^{-14}$ | +0.0060 (0.0057) | 0.393 |
| Subfamily, age 20–70 ($n = 118$) | +0.5120 | 0.0705 | $3.82 \times 10^{-13}$ | +0.0056 (0.0405) | 0.371 |
| Subfamily, without CMV | — | — | — | +0.0114 ($1.99 \times 10^{-5}$) | 0.109 |
| Top-25 share ($\log_{10} \mathrm{Apex}_{25}$) | +0.1985 | 0.0229 | $4.62 \times 10^{-18}$ | — | — |
| **B. Replicate-decoupled longitudinal $\Delta\Omega$ (Pogorelyy same-day rep1/rep2; Minervina 2019/2018)** | | | | | |
| Donor | $\Omega_{0,\text{rep1}}$ | $\Omega_{0,\text{rep2}}$ | $\Delta\Omega_{\text{coupled}}$ | $\Delta\Omega_{\text{indep-ac}}$ | $\Delta\Omega_{\text{indep-both}}$ |
| Pogorelyy P1 | −2.177 | −2.134 | −0.176 | −0.183 | −0.226 |
| Pogorelyy P2 | −2.149 | −2.149 | −0.217 | −0.224 | −0.225 |
| Pogorelyy Q1 | −1.100 | −1.081 | −0.652 | −0.650 | −0.670 |
| Pogorelyy Q2 | −1.412 | −1.401 | −0.133 | −0.126 | −0.137 |
| Pogorelyy S1 | −2.002 | −2.026 | −0.263 | −0.282 | −0.259 |
| Pogorelyy S2 | −2.122 | −2.035 | −0.199 | −0.261 | −0.348 |
| Minervina M (2019/18) | −1.393 | −1.428 | −0.006 | −0.033 | +0.002 |
| Minervina W (2019/18) | −1.288 | −1.131 | +0.106 | +0.102 | −0.055 |

[6] Sean Nolan, Marissa Vignali, Mark Klinger, Jennifer N. Dines, Ian M. Kaplan, Emily Svejnoha, Tracy Craft, Katie Boland, Mitch Pesesky, Rachel M. Gittelman, Thomas M. Snyder, Christopher J.

Gooley, Simona Semprini, Claudio Cerchione, Massimiliano Mazza, Ottavia M. Delmonte, Kerry Dobbs, Gonzalo Carreño-Tarragona, Santiago Barrio, Vittorio Sambri, Giovanni Martinelli, Jason D. Goldman, James R. Heath, Luigi D. Notarangelo, Jonathan M. Carlson, Joaquin Martinez-Lopez, and Harlan S. Robins. A large-scale database of T-cell receptor beta (TCR$\beta$) sequences and binding associations from natural and synthetic exposure to SARS-CoV-2. *Research square*, pages rs.3.rs–51964, 2020. doi: 10.21203/rs.3.rs-51964/v1.
